# Acute stress alters dorsal anterior cingulate GABA dynamics: an interleaved 7T fMRS-fMRI study

**DOI:** 10.64898/2026.12.09.772572

**Authors:** Antonia Kaiser, Erno J. Hermans, Tin Jurhar, Odile A. van den Heuvel, Anne Marije Kaag, Clemens Kirschbaum, Paul J. Lucassen, van der Zwaag Wietske, Liesbeth Reneman, Hanno L. Tan, Anouk Schrantee

## Abstract

Acute stress engages large-scale cortical networks that are also involved in cardiac autonomic regulation. However, the neurochemical regulation of these circuits in humans remains poorly characterised. We used interleaved functional MRS and fMRI at 7T to measure GABA in the dorsal anterior cingulate cortex (dACC), the functional connectivity of this region, and salience–executive network connectivity, as well as cardiac, endocrine and affective responses to acute stress. Fifty-six healthy males were assigned to either an adapted socially evaluated cold pressor task (stress induction; n=28) or a matched control task (control condition; n=28). 1H-MRS spectra from a dACC voxel and whole-brain fMRI volumes were acquired within a single interleaved fMRI-MRS protocol, in six ∼5-min blocks, one at baseline and from ∼20 min post stress-induction. alongside physiological and subjective stress measures: continuous heart rate (HR) and heart-rate variability (HRV), salivary cortisol level, and self-reported affect. The stress group showed greater increases in negative affect (d = 0.79, pFDR < .01) and heart rate (d = 0.66, pFDR < .01), whereas cortisol and HRV reactivity did not differ significantly between groups. GABA/total Creatine (tCr) showed a significant group × time interaction (F(5,100) = 2.96, p = .02), reflecting a decrease after the stressor in the stress vs the control group. In contrast, Glutamate/tCr showed no significant group x time interaction (F(5, 244) = 2.05, p = .07). Neither the connectivity of the fMRS region nor salience–executive network connectivity showed a group × time interaction, whereas whole-brain connectivity increased more in the stress group. Moveover, no significant associations between dACC GABA, connectivity and cardiac measures were found at baseline (except HR/HRV) or after the induction, in either group (FDR-corrected). These findings indicate that acute stress transiently decreases dACC GABA, without detectable changes in the connectivity of this region or between the salience and executive networks. Dynamic fMRS, interleaved with fMRI, captured this time-varying neurochemical response, which a single post-stress measurement would likely have missed. Future studies combining continuous GABA measurements with denser physiological sampling could clarify how stress-induced GABA changes relate to the slower endocrine response and to downstream network effects.

## INTRODUCTION

Exposure to stress activates a range of affective, neural and physiological processes involving both the brain and peripheral systems. Acute stress triggers a coordinated response involving the autonomic nervous system (ANS) and the hypothalamic–pituitary–adrenal (HPA) axis. More specifically, centrally mediated changes in ANS activity rapidly increase heart rate and blood pressure ^1,2^, typically accompanied by reductions in vagally mediated heart rate variability (HRV). In parallel, activation of the HPA axis leads to the release of cortisol, which follows a slower time course and generally peaks approximately 20–40 minutes after stressor onset ^3^. Although these responses are adaptive in the short term, more chronic or severe forms of stress have been associated with an increased risk of adverse mental and cardiovascular outcomes ^4,5^. At the neural level, acute stress rapidly alters the functional organization of large-scale brain networks, shifting the balance towards increased salience processing and altered executive control ^6^. Despite substantial knowledge about the individual physiological and neural responses to stress, less is known about how these responses interact, particularly how stress affects local cortical neurochemistry and how neurochemical changes relate to large-scale brain dynamics and cardiac autonomic regulation.

γ-aminobutyric acid (GABA), the principal inhibitory neurotransmitter in the human brain, is a plausible contributor to the regulation of stress-responsive circuits, and has been implicated in psychopathology ^7,8^. Pharmacological enhancement of GABA-A receptor function, for example by benzodiazepines, generally produces anxiolytic effects, whereas reduced GABA-A receptor function can produce anxiogenic effects ^9,10^. Preclinical work further indicates that acute stress can rapidly alter GABAergic neurotransmission and receptor function, although the direction and magnitude of these effects depend on the stressor and brain region studied ^11–13^. In humans, magnetic resonance spectroscopy (MRS) provides a non-invasive measure of regional GABA concentration and is therefore well suited for examining its response to acute stress. However, existing findings are inconsistent. In healthy volunteers, Hasler et al. ^14^ reported a reduction in prefrontal GABA during threat of shock (anticipation of unpredictable electric shocks), whereas Houtepen et al. ^15^ found no change 30 minutes after a Trier Social Stress Test. These studies differed in stressor type, MR acquisition and the delay between stressor and measurement, which may contribute to these apparently divergent findings and raise the possibility that acute stress-related GABA responses are transient and temporally complex.

The potential relevance of cortical GABA extends beyond local neurochemistry to the functional organization of stress-responsive brain networks. Acute stress in humans is associated with rapid changes in large-scale functional connectivity, including increased engagement of salience-related regions and altered executive control ^6,16,17^. The dorsal anterior cingulate cortex (dACC) is particularly relevant in this context because it participates in salience processing and emotion regulation and cognitive control, while also forming part of the cortical circuitry involved in autonomic regulation ^18^. Previous work has further linked prefrontal GABA levels to the strength of fronto-limbic connectivity ^19^, suggesting that local inhibitory neurochemistry may relate to the functional organization of stress-responsive networks. These cortical and limbic systems also contribute to cardiac autonomic regulation. In particular, the cingulate cortex, anterior insula, and amygdala form components of the central autonomic network, through which cognitive and affective appraisal of environmental demands is translated into autonomic responses ^5,20,21^. Activity and connectivity within these regions have been associated with HRV, an index of cardiac autonomic regulation, both at rest and during acute stress ^22^. Higher HRV has been associated with more flexible adaptation to and faster recovery from stress, whereas lower HRV is associated with a stressed state. ^18,23–25^. Thus, cortical GABA, large-scale functional connectivity, and cardiac autonomic regulation are all involved in the stress response. However, it remains unclear whether an acute stress-related change in cortical GABA is accompanied by corresponding changes in large-scale network connectivity, or whether either of these neural measures covaries with cardiac autonomic responses. These measures may further also be differentially sensitive to the different phases of the stress response.

An additional challenge is that these different components of the stress response may follow distinct temporal trajectories. Whereas autonomic responses, including changes in heart rate and HRV, occur rapidly following stressor onset, cortisol responses develop more gradually. The temporal dynamics of stress-related changes in cortical neurochemistry and functional connectivity remain less clear. Previous human MRS studies of acute stress have measured GABA at a single time point after the stressor, with considerable variation in the delay between stressor onset and measurement ^14,15^. If stress-related GABA changes are transient, such designs may capture different phases of the response or miss changes altogether. Functional MRS (fMRS) allows neurochemical changes to be tracked repeatedly over time. When interleaved with functional MRI (fMRI), it further allows these changes to be related to concurrent changes in functional connectivity within the same session ^26,27^. This approach may therefore provide insight into the temporal dynamics and potential interactions between cortical neurochemistry, large-scale functional connectivity and peripheral physiological responses to acute stress.

The present study used an interleaved 7T functional MRS/fMRI protocol to examine changes in dACC GABA and glutamate levels, large-scale functional connectivity and cardiac autonomic measures, following an adapted socially evaluated cold-pressor task (SECPT), which combines cold exposure with social evaluation and mental arithmetic. This stressor has previously been shown to increase heart rate within minutes, while salivary cortisol responses to acute stressors peak on average ∼27 minutes after stressor onset ^3^. Repeated measurements enabled us to characterize the temporal trajectories of these measures and assess their mutual relationships. We hypothesised that stress would (i) increase heart rate, salivary cortisol and negative affect, and decrease HRV; (ii) decrease dACC GABA ^14^, with dACC glutamate as a secondary outcome; (iii) alter dACC-voxel connectivity strength and connectivity between the salience and executive control networks ^6,28^; and (iv) moderate the associations between dACC GABA, functional connectivity and cardiac autonomic measures.

## METHODS

### Participants

We recruited 62 male participants through online advertisements and posters. Only men were included, so that the sex pairing between experimenter and participant was the same for everyone (all inductions were conducted by the same male experimenter), and because salivary cortisol responses to stress can differ across menstrual-cycle phases and are often attenuated in women using oral contraceptives ^29,30^. Inclusion criteria were 1) age between 18 and 35, 2) no diagnosis of a psychiatric, neurologic, or cardiovascular condition, and 3) Dutch and English proficiency. Exclusion criteria were 1) smoking, 2) any cardiac abnormality as determined by an electrocardiogram (ECG) evaluated by a cardiologist, 3) hazardous alcohol or drug use, assessed with the Alcohol Use Disorders Identification Test (AUDIT, score > 11) ^31^ and the Drug Use Disorders Identification Test (DUDIT, score > 11) ^32^, respectively, using cut-offs in line with previous research in predominantly student samples ^33^, 4) MRI contra-indications, and 5) high self-reported stress levels as determined on the Perceived Stress Scale (PSS, score > 26) ^34^. The study was approved by the ethics board of the University of Amsterdam and conducted in accordance with the Declaration of Helsinki. This study was conducted at the Spinoza Centre for Neuroimaging in Amsterdam, Netherlands and all participants provided written informed consent.

### Design and procedures

Participants were assigned to the control or stress condition so that the groups were balanced on age, AUDIT, DUDIT and PSS scores, and estimated IQ (Dutch Adult Reading Test; ^35^). During allocation, we monitored group means and standard deviations for these variables. The resulting groups did not differ on any of them (Table 1). Participants were invited twice, once for a screening, and once for the scanning appointment. During the screening session, participants filled in additional questionnaires: the Beck Depression Inventory II ^36^, the Symptom Checklist-90 Revised SCL-90-R (Pearson, United States), and the Trait Scale of the State-Trait Anxiety Inventory STAI-T ^37^ to characterise depressive symptoms, general psychopathology and trait anxiety. Additionally, they underwent an ECG to assess cardiac abnormalities, and went into a mock scanner to get used to the scanner environment. Scanning appointments were scheduled between 13:00 and 21:00 h. This avoided the morning, when cortisol levels are high and decline steeply, and kept baseline cortisol relatively low and stable ^38–40^ (scan times in Table 1). Participants were instructed to refrain from exercise and from caffeine, drug, and alcohol consumption for 24 hours before their appointment, and not to eat for three hours beforehand. Adherence was confirmed verbally on arrival. Upon arrival, they were given 45 minutes of acclimatization time, during which a 10-second-long baseline 12-lead ECG was recorded. The scan session itself lasted approximately ninety minutes and consisted of a pre-induction anatomical image, and an interleaved functional MRS and functional magnetic resonance imaging (fMRI) scan, a stress or control induction (∼7 minutes) for which participants were rolled out of the scanner, but remained on the scanner bed, and one post-induction anatomical image and two post-induction interleaved fMRS/fMRI scans, separated by one of the five saliva samples (55 minutes). Upon completion, we recorded another one-minute-long post-induction 12-lead ECG (Figure 1).

**Figure 1.**
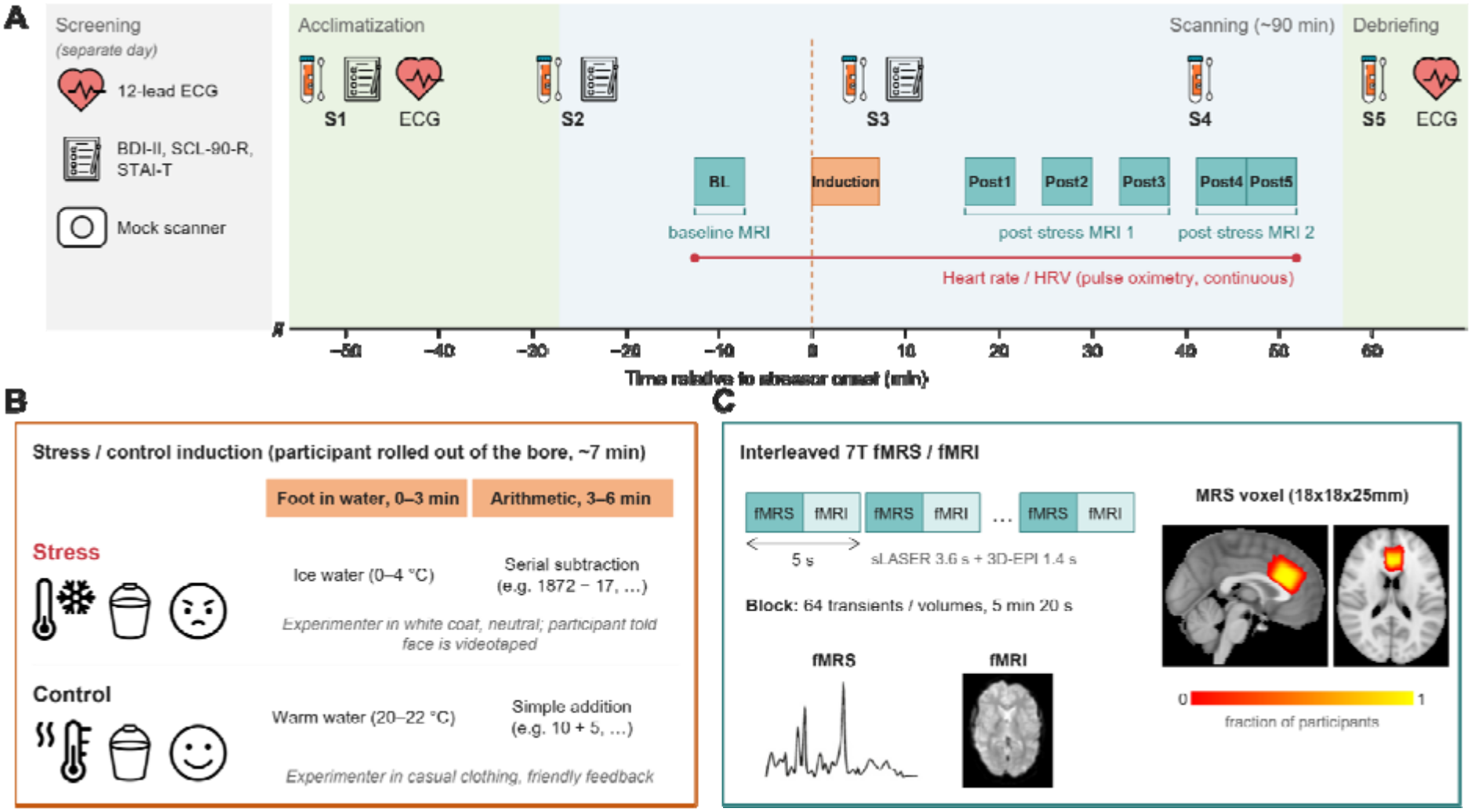
Study design. (A) Screening and scanning appointments. Timeline relative to stressor onset (0 min). Interleaved fMRS/fMRI was acquired at baseline (BL) and in five post-induction blocks (Post1–Post5; mean block times from Supplementary Table 10), split over two post-stress scans separated by saliva sample S4. Saliva samples (S1–S5), PANAS ratings (S1–S3) and 12-lead ECGs are shown at their mean sampling times; heart rate was recorded continuously by pulse oximetry from baseline to Post5. (B) Stress and control inductions, performed outside the bore: right foot in ice-cold (0–4 °C) or warm (20–22 °C) water for 3 min, followed by 3 min of serial subtraction or simple addition. (C) Interleaved acquisition (one sLASER transient and one 3D-EPI volume every 5 s); each block comprises 64 transients (NSA = 64). Inset: dACC voxel placement (18 × 18 × 25 mm) across participants.

**Table 1.** Participant characteristics. Values are mean ± SD. Group differences were tested with Mann–Whitney U tests or Welch’s t-test (AUDIT); the statistic column gives U or t, respectively. Age in years. PSS, Perceived Stress Scale; IQ, estimated from the Dutch Adult Reading Test; AUDIT, Alcohol Use Disorders Identification Test; DUDIT, Drug Use Disorders Identification Test; BDI, Beck Depression Inventory-II; STAI-T, State-Trait Anxiety Inventory, trait scale; SCL-90-R, Symptom Checklist-90-Revised (total score). Session start: pre-stressor clock time.

| **Variable** | **Control<br>(n=28)** | **Stress<br>(n=28)** | **Test** | **Statistic** | **p-value** |
|---|---|---|---|---|---|
| Age | 30.46 ± 3.10 | 30.18 ± 2.65 | Mann-Whitney U | 428 | *0.56* |
| PSS | 8.46 ± 3.88 | 9.04 ± 4.45 | Mann-Whitney U | 367 | *0.69* |
| IQ | 100.54 ± 7.97 | 100.54 ± 6.26 | Mann-Whitney U | 434 | *0.49* |
| AUDIT | 5.11 ± 3.31 | 5.18 ± 2.74 | Welch t-test | -0.088 | *0.93* |
| DUDIT | 1.68 ± 2.28 | 1.39 ± 1.99 | Mann-Whitney U | 413.5 | *0.70* |
| BDI | 2.71 ± 2.88 | 2.50 ± 4.59 | Mann-Whitney U | 471.5 | *0.18* |
| STAI-T | 33.39 ± 7.39 | 32.21 ± 6.73 | Mann-Whitney U | 428 | *0.56* |
| SCL_total | 114.79 ± 22.12 | 108.96 ± 24.05 | Mann-Whitney U | 493.5 | *0.10* |
| Session start | 16:53 ± 102 min | 17:06 ± 122 min | Mann–Whitney U | 365.5 | *0.67* |

*Analysis blocks.* The interleaved acquisition yielded one fMRS transient and one fMRI volume every 5 s. For all block-wise analyses, the data were divided into six blocks of 64 dynamics (5 min 20 s each; Figure 1): one baseline block (BL) and five post-induction blocks. Post1–Post3 were taken from post-stress MRI 1 (dynamics 1–64, 81–144 and 161–224; the intervening dynamics were not used, so that all blocks contained the same number of transients, to ensure equal (t)SNR), and Post4–Post5 from post-stress MRI 2 (dynamics 1–64 and 65–128). On average, the post-induction blocks were centred at 19, 27, 36, 44, and 52 min after stressor onset (Supplementary Table 10). The same blocks were used for fMRS, fMRI and heart-rate analyses.

### Stress and control induction

The stress task was an adapted Socially Evaluated Cold Pressor Task (SECPT) ^41^, which combines psychological (social evaluation) and physical (cold water) stressors into one paradigm. All inductions were conducted by the same male experimenter, whom none of the participants knew beforehand, and took place in the scanner room. For the procedure, the participant remained on the scanner bed, but was rolled out of the MRI bore. In the stress condition, the experimenter was wearing a white coat and gloves and maintained a neutral expression. Additionally, participants were told that their facial expression would be videotaped for further analyses, even though videotaping was not carried out. After short instructions, stress was induced using the adapted SECPT as follows: the participant’s right foot was submerged in ice cold water (0–4 °C) for three minutes, followed by a three-minute mental arithmetic subtraction task (our addition to the original SECPT), adapted from the Trier Social Stress Test ^42^. In the control condition, the experimenter wore casual clothing and gave friendly, positive feedback. The cold water was replaced by warm water (20 – 22 °C) and the participants were given simple additions to solve instead of difficult subtractions.

### Physiological and subjective stress parameters

#### ECG

As a clinical safety measure, standard 12-lead ECGs were recorded at the mock scanning session to exclude pre-existing cardiac abnormalities, and again before and after the intervention (Figure 1) to check whether the intervention induced clinically relevant ECG changes. A cardiologist blinded to condition (HLT) evaluated all ECGs using conventional clinical criteria. Quantitative criteria were heart rate, PQ duration, QRS duration, QT duration, heart-rate-corrected QT duration (QTc; Bazett correction), QRS axis, and QRS amplitude, each assessed against standard limits of normality. Qualitative criteria were the presence of ST-segment elevation or depression and of abnormal ST-segment morphology, such as a Brugada-type pattern.

#### Heart rate and heart-rate variability

Heart rate was recorded continuously during the MRI scans and stress induction using the scanner-integrated photoplethysmographic pulse oximeter. Pulse signal quality was reduced by gradient-related interference, participant motion and, during cold-water immersion, reduced peripheral perfusion. The pulse recordings were processed using the HERA toolbox in MATLAB (https://github.com/can-lab/hera). Pulse peak detections were visually inspected in HERA. Missed peaks were manually added, duplicate detections were deleted, and periods in which individual beats could not be reliably identified were flagged for rejection. RMSSD was calculated from successive interbeat intervals (IBIs) within contiguous runs of retained intervals, pooling those differences across runs. Instantaneous heart rate was subsequently calculated from each cleaned IBI as HR=60/IBI, with the IBI expressed in seconds, and reported in beats per minute (BPM). Heart rate variability was quantified as the root mean square of successive differences (RMSSD) between adjacent cleaned IBIs: RMSSD = √[(1/(N − 1)) ∑ᵢ₌₁ᴺ⁻¹ (IBIᵢ₊₁ − IBIᵢ)²].

For the block-wise analyses, mean HR and RMSSD were calculated over the recording period of each analysis block (see *Analysis blocks*). HR during the stress induction was averaged over the full induction period.

#### Cortisol

Saliva samples were collected at five time points to assess the hypothalamic–pituitary–adrenal (HPA) axis response. Salivary cortisol concentrations (nmol/L) were measured at mean sampling times of −51.0, −25.6, +7.1, +41.6, and +60.2 min relative to induction onset (Figure 1 and Supplementary Table 10). during the experimental procedure as a measure of HPA response (Figure 1). Saliva samples were collected with a cotton swab and stored in Salivette© (SARSTEDT AG & Co. KG, Nümbrecht, Germany) cortisol tubes (batch number 51/05) at −20 °C until further analysis ^42^. After thawing, samples were centrifuged at 3,000 rpm for 5 min, which resulted in a clear supernatant of low viscosity. Salivary concentrations were measured using commercially available chemiluminescence immunoassay with high sensitivity (Tecan - IBL International, Hamburg, Germany; catalogue number R62111). The intra and interassay coefficients of variance were below 9%. The first two timepoints of cortisol taken before the induction were averaged to one baseline measure. Participants with more than 10nmol/L deviation between these two points were excluded, and participants’ salivary cortisol concentrations exceeding 30nmol/L were excluded ^43^.

*Subjective rating* - A brief form of the Positive and Negative Affect Schedule PANAS-SF ^44^, which reflects current emotional state, was administered upon arrival of the participant, before the start of the first fMRS-fMRI scan, and right after the stress (or control) induction. Both pre-induction timepoints were averaged into one baseline measure.

### MR acquisition

All data was acquired using a Philips 7T Achieva MR scanner (Philips Medical Systems, The Netherlands) equipped with a 2Tx/32Rx rf-coil. A T1-weighted (T1w) structural scan was acquired for each participant (TR/TE/FA = 5/2 ms; FOV = 246x246x180mm; voxel size = 0.85x0.85x1mm; flip angle = 7°) to facilitate MRS voxel placement. FMRS and fMRI timepoint measurements were interleaved, with a combined dynamic scan time of 5s ^45,46^. Single voxel fMRS data were acquired using an sLASER sequence with FOCI refocusing pulses and VAPOR water suppression (TR/TE = 3600/36ms; bandwidth = 3kHz; 1024 data-points). A voxel of 18×18×25 mm was placed anterior and superior to the genu of the corporus callosum in the sagittal plane of the dACC for MRS (Figure 2). Prior to the timeseries, two unsuppressed water spectra were obtained for eddy current correction. FMRI data were acquired using a 3D-EPI sequence (TRvol/TE = 1400/30ms; matrix size = 128x128x68; voxel size = 1.875x1.875x2mm; SENSE AP=4, FH=2; flip angle = 10°). We used dynamically alternating linear shims and a shared set of static second order terms to optimize shim settings for both the fMRS and fMRI acquisition ^47^. We acquired 64 spectral transients and fMRI volumes before (MRI BL), and 368 spectral transients and fMRI volumes after the stress induction divided into two acquisitions separated by a saliva sampling (post-stress MRI 1 = 240; post-stress MRI 2 = 128). Philips SMART planning was used to ensure stable voxel placement through the scan. During the scans, participants were instructed to look at a fixation cross.

**Figure 2.**
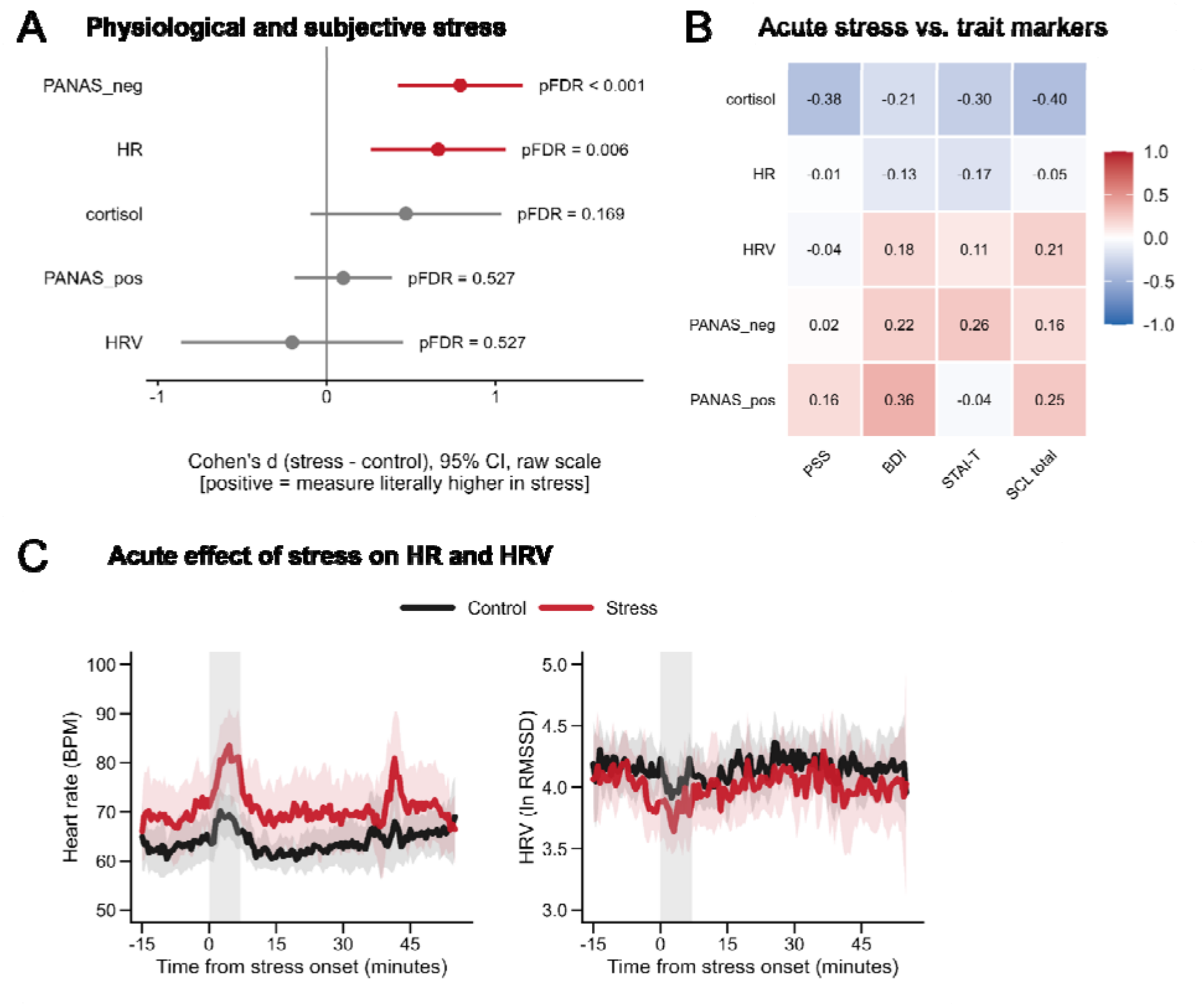
Physiological and subjective stress reactivity. **A)** Adjusted group differences (Cohen’s *d*, stress vs. control) for peak reactivity across the five stress measures, with 95% CIs; red markers indicate FDR-corrected *p*<.05. **B)** Spearman correlations between acute stress reactivity and trait-level questionnaire scores (PSS, BDI, STAI-T, SCL-90-R total) in the stress group; no associations survived FDR correction. **C)** Heart rate (left) and HRV (ln RMSSD, right) across the session in control (black) and stress (red) groups; shaded grey region indicates the stress/control induction window; shading around lines denotes 95% CI. For visualization, beat-level heart rate (HR) and precomputed moving RMSSD values were averaged within 30-second bins for each participant and then averaged across participants within each group.

### fMRS processing

Processing of MR spectra was conducted using in-house MatLab (R2019a) scripts and LCModel (Version 6.3-1L). Raw data were phase- and amplitude corrected before coil combination. Subsequently, data were corrected for eddy currents, and spectral registration was used to correct for frequency and phase drifts ^48^. Individual transients were averaged in blocks of 64 (corresponding to 5 min 20 s per block), yielding six time bins (see section *Analysis blocks*). All blocks were averaged and fitted using a basis set containing 19 simulated metabolites and a measured macromolecular baseline (https://github.com/mrshub/mm-consensus-data-collection ^49^). Voxel tissue fractions were obtained from fMRIprep derived segmentations, and were used to perform partial volume correction on the metabolite concentrations. As the metabolites were acquired in three separate scans, metabolite estimates were normalized to total creatine (tCr) from the corresponding scan, yielding GABA/tCr and glutamate/tCr ratios. GABA and glutamate estimates with a %SD > 40 were omitted from analysis. Additionally, we excluded spectra with a SNR < 30 and a full-width half-maximum (FWHM) > 0.05ppm. For details on acquisition and analyses, see the MRSinMRS checklist ^50^ (Supplementary Table 1).

### fMRI processing

fMRI data were preprocessed with fMRIPrep v20.1.1 (^51^; RRID: SCR_016216) without ICA-AROMA, and further processed with in-house Python scripts (NumPy, nibabel, nilearn). The Brainnetome atlas (246 parcels ^52^), transformed to MNI152NLin2009cAsym space, was resampled onto each participant’s functional grid.

Runs were divided into the same six blocks of 64 volumes as the fMRS data (see *Analysis blocks*). Volumes with framewise displacement (FD) ≥ 0.5 mm were censored, together with volumes between two censored volumes fewer than four volumes apart. Nuisance regression was performed separately for each block on the retained volumes, so that all blocks were cleaned with the same model and high-pass filter. Regressors were the mean white-matter and cerebrospinal-fluid signals, the six rigid-body motion parameters, and discrete cosine regressors (128-s high-pass filter). Voxels with a temporal signal-to-noise ratio below 0.3 × the run’s median were excluded, and cortical parcels were further restricted to grey matter (fMRIPrep probability > 0.1). Parcels were included if at least 50% of their voxels passed these criteria in all runs of a participant, and parcel time series were averaged over these voxels.

For each block, Pearson correlations between parcel time series were Fisher z-transformed into a signed 246 × 246 connectivity matrix. *dACC-voxel connectivity strength* was the mean nodal strength of the two Brainnetome parcels that overlapped most with the fMRS voxel (A32p, left and right), and thus reflects the connectivity of the voxel region with the rest of the brain. Salience-network (SN) and executive-control-network (ECN) parcels were defined a priori from the model of Hermans et al. ^6^, retaining only parcels with adequate signal in at least 90% of participants (Supplementary Table 2). *Between-network (ECN–SN) connectivity* was defined as the mean Fisher z-transformed correlation across all pairs consisting of one SN and one ECN parcel, and within-network connectivity as the mean across all pairs of parcels within the same network. Whole-brain strength (the mean nodal strength across all included parcels) was included as a covariate for dACC-voxel connectivity strength, and global connectivity (the mean connection weight across all pairs of included parcels) for between- and within-network connectivity.

Blocks were excluded if mean FD exceeded 0.5 mm or fewer than 32 volumes remained after censoring. Participants were excluded from the connectivity analyses if the baseline block or more than half of the post-intervention blocks were excluded.

### Statistical analysis

#### General statistical procedures

Statistical analyses were performed in R [version 4.5.2] ^53^. Linear mixed-effects models were fitted using the lmer function from the lme4 package ^54^. Statistical inference was performed using lmerTest, with F-tests and Satterthwaite-approximated degrees of freedom ^55^. Post-hoc comparisons and estimated marginal means were calculated using emmeans ^56^. Model assumptions were assessed by visual inspection of residual and quantile–quantile plots. All tests were two-sided, with statistical significance set at p < 0.05. Where indicated, multiple comparisons were controlled using the Benjamini–Hochberg false-discovery rate (FDR) procedure ^57^. Effect estimates are reported with 95% confidence intervals.

#### Physiological and subjective stress indices

A peak reactivity score was calculated for each measure (cortisol, HR, HRV, PANAS positive and negative affect) as the maximal deviation from each participant’s pre-induction baseline, signed such that positive values reflect the expected direction of a stress response ^58^. For cortisol and PANAS reactivity post-induction assessments were used, whereas HR and HRV reactivity was derived from the estimates during the acute induction window (∼0–7 min post-onset). Group differences were assessed using ANCOVA (peak value regressed on group and baseline), to account for each participant’s own pre-induction level using the baseline–outcome relationship estimated from the data ^59^. As a sensitivity analysis, we tested whether pre-stressor clock time was associated with peak cortisol reactivity, adjusting for condition, and examined the time of day × condition interaction. Effect sizes are reported as the adjusted group difference standardized by the pooled SD of the raw outcome. Comparisons were FDR-corrected across five tests. To examine whether acute stress reactivity was associated with trait-level stress vulnerability, Spearman correlations were computed between baseline-to-peak reactivity for each measure and four questionnaires (PSS, BDI, STAI-T, SCL-90-R). Comparisons were FDR-corrected for multiple comparisons. Post hoc comparisons assessed baseline-adjusted peak values per block, estimated for each group, using estimated marginal means and compared between them.

#### MRS and functional connectivity

GABA/tCr and glutamate/tCr ratios were analyzed using linear mixed-effects models including group (stress vs control condition), block (BL and Post1–Post5), and their interaction as fixed effects, with a participant-specific random intercept. Equivalent models were fitted for the two primary connectivity outcomes, dACC-voxel strength and ECN–SN mean edge connectivity. Both models included mean blockwise framewise displacement (FD) as a covariate. The dACC model also included whole-brain strength, and the ECN–SN model included global mean edge connectivity. Exploratory models for ECN and SN nodal strength and for occipital-lobe strength, a regional negative control, included FD and whole-brain strength. Group-by-block interactions were also tested for whole-brain strength, global mean edge connectivity, and mean FD in models without additional covariates. Significant group-by-block interactions were followed by estimated marginal-means comparisons examining changes from baseline within each group and group differences within each block.

#### Associations between physiological, neurochemical, and functional-connectivity responses

Linear mixed-effects models examined whether associations between physiological or neurochemical responses and functional-connectivity changes differed between the stress and control groups. The connectivity outcomes were dynamic changes in dACC-voxel strength and ECN–SN connectivity strength, calculated for each post-induction block relative to BL. The predictors comprised acute HR and HRV responses during the induction relative to baseline, as well as dynamic HRV and GABA/tCr changes calculated for each post-induction block relative to BL. Each connectivity outcome was analyzed separately in relation to each of the four predictors. Models included the predictor, group, their interaction, and post-induction block as fixed effects, with a participant-specific random intercept. The predictor-by-group interaction tested whether the association differed between the stress and control groups. The resulting eight interaction tests were FDR-corrected. Group-specific regression slopes and 95% confidence intervals were estimated to characterize the associations.

## RESULTS

### Participants

Data from 62 healthy male participants were initially acquired for this study. However, due to incomplete data from six participants, the final analysis included 56 complete datasets, with 28 participants assigned to the control and 28 to the stress condition. Participant characteristics can be found in Table 1.

### Stress induction

All ECGs recorded before and after the stress induction were within normal limits in both groups. Heart rate, conduction intervals, QRS axis, and QRS amplitude fell within the limits of normality in every participant, and no ST-segment deviation or abnormal ST-segment morphology was observed. HR and HRV signal quality during the stress/control induction period was substantially affected by acquisition difficulties at 7T, resulting in a considerable reduction in the number of participants with usable HR/HRV data (*n* = 11 stress, 14 control) relative to cortisol and PANAS (*n* = 24–28 per group). Adjusted group differences for all five reactivity measures are shown in Figure 2 and reported in Supplementary Table 3. Negative affect showed the largest adjusted group difference in reactivity (*d* = 0.79, 95% CI [0.42, 1.16], pFDR < .001); it decreased in controls (mean change = −3.34 points, 95% CI [−4.06, −2.61], pFDR < .001), while the estimated change in the stress group was close to zero (mean change = −0.14 points, 95% CI [−1.41, 1.12], pFDR = .819). Heart rate also shows a group difference in reactivity (*d* = 0.66, 95% CI [0.26, 1.06], *p*FDR = .006); from baseline to the stressor window, estimated heart rate increased by 2.26 bpm in the control group (95% CI [0.81, 3.70]) and by 2.95 bpm in the stress group (95% CI [0.21, 5.70]). Cortisol (*d* = 0.47, 95% CI [−0.10, 1.03], *p*FDR = .169), HRV (*d* = 0.20, 95% CI [−0.45, 0.86], *p*FDR = .527) and positive affect (*d* = −0.10, 95% CI [−0.39, 0.19], *p*FDR = .527) reactivity did not differ significantly between groups.

In a sensitivity analysis, pre-stressor clock time was not associated with peak cortisol reactivity after adjustment for condition (B = −0.26 nmol/L per hour, 95% CI [−0.91, 0.40], p = .431) or after additional adjustment for mean pre-stressor cortisol (B = −0.22 nmol/L per hour, 95% CI [−0.81, 0.36], p = .444). The time-of-day × condition interaction was also nonsignificant in the baseline-adjusted model (p = .275). Notably, the continuous heart rate recordings (Figure 2c) also showed a second, transient increase in heart rate (and decrease in HRV) at approximately 40 min after stressor onset, most predominantly in the stress group, coinciding with the saliva sample collected between the two post-stress scans (see *Discussion*). Within the stress group, acute stress reactivity was not associated with trait-level vulnerability after FDR correction (Spearman ρ = −0.40 to 0.36, all pFDR ≥ 0.42; Supplementary Table 4). Correlations in the control group, reported for reference, were likewise non-significant (all pFDR ≥ 0.20; Supplementary Table 4).

### MRS of GABA and glutamate

Following metabolite-specific quality control, 296 glutamate/tCr observations from 53 participants and 125 GABA/tCr observations from 44 participants were retained for the primary linear mixed-effects analyses. Spectral quality remained broadly stable across the six blocks, with no systematic deterioration in signal-to-noise ratio or linewidth over time. Glutamate CRLB was consistently low, whereas GABA CRLB was higher and more variable, particularly in the stress group (Supplementary Table 5).

GABA/tCr demonstrated a significant group-by-time interaction (*F*(5, 100) = 2.96, *p* = .016) (Fig. 3B). This interaction reflected divergent and temporally variable trajectories: GABA/tCr generally increased relative to baseline in the control group, whereas the stress group showed an initial reduction (Post1, ∼7 min), followed by a transient return to baseline, and then a second reduction at Post 4 (Supplementary Table 6). At Post 1, GABA/tCr was lower in the stress group than in the control group (estimated difference = −0.037, 95% CI [−0.068, −0.007], uncorrected *p* = .017). By contrast, glutamate/tCr showed no statistically significant group-by-time interaction (*F*(5, 244) = 2.05, *p* = .072) (Fig. 3).

**Figure 3.**
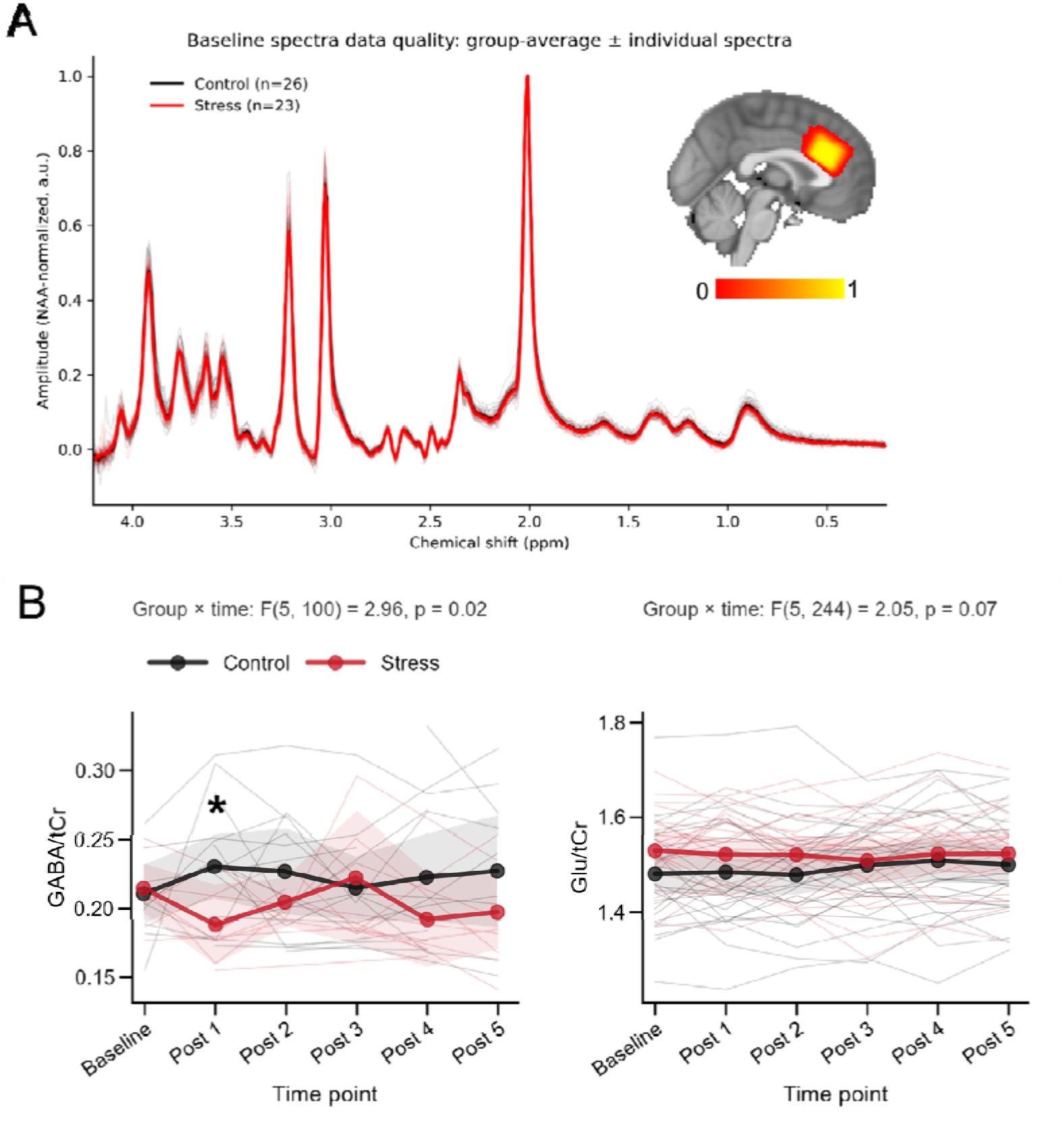
MRS outcomes. **A)** Individual and group-average ¹H spectra from the dACC voxel at baseline. Thin lines show individual participants that passed QC for glutamate (Glu) estimation; bold lines show the group mean (control, black, n = 26; stress, red, n = 23). Inset shows the fraction voxel overlap across participants. **B)** Relative concentrations of GABA (left) and Glu (right), relative to total creatine (tCr). Thin lines represent individual participant trajectories, while thicker lines and points indicate group means; shaded ribbons represent 95% confidence intervals. Displayed statistics represent group × time interactions from linear mixed-effects models including a participant-specific random intercept.

### Functional connectivity changes

Linear mixed-effects models showed no significant group-by-time interaction for dACC-voxel connectivity strength (*F*(5, 248.5) = 1.27, *p* = .276) , or between-network (ECN–SN) connectivity (*F*(5, 248.9) = 2.02, *p* = .077 ; Fig. 4; Supplementary Table 7). In exploratory analyses of within-network strength, salience-network strength showed a trend-level group-by-time interaction (F(5, 251.5) = 1.96, p = .086), with numerically larger increases from baseline in the stress group, whereas executive-network strength did not (F(5, 249.9) = 0.62, p = .682; Supplementary Table 7).

**Figure 4.**
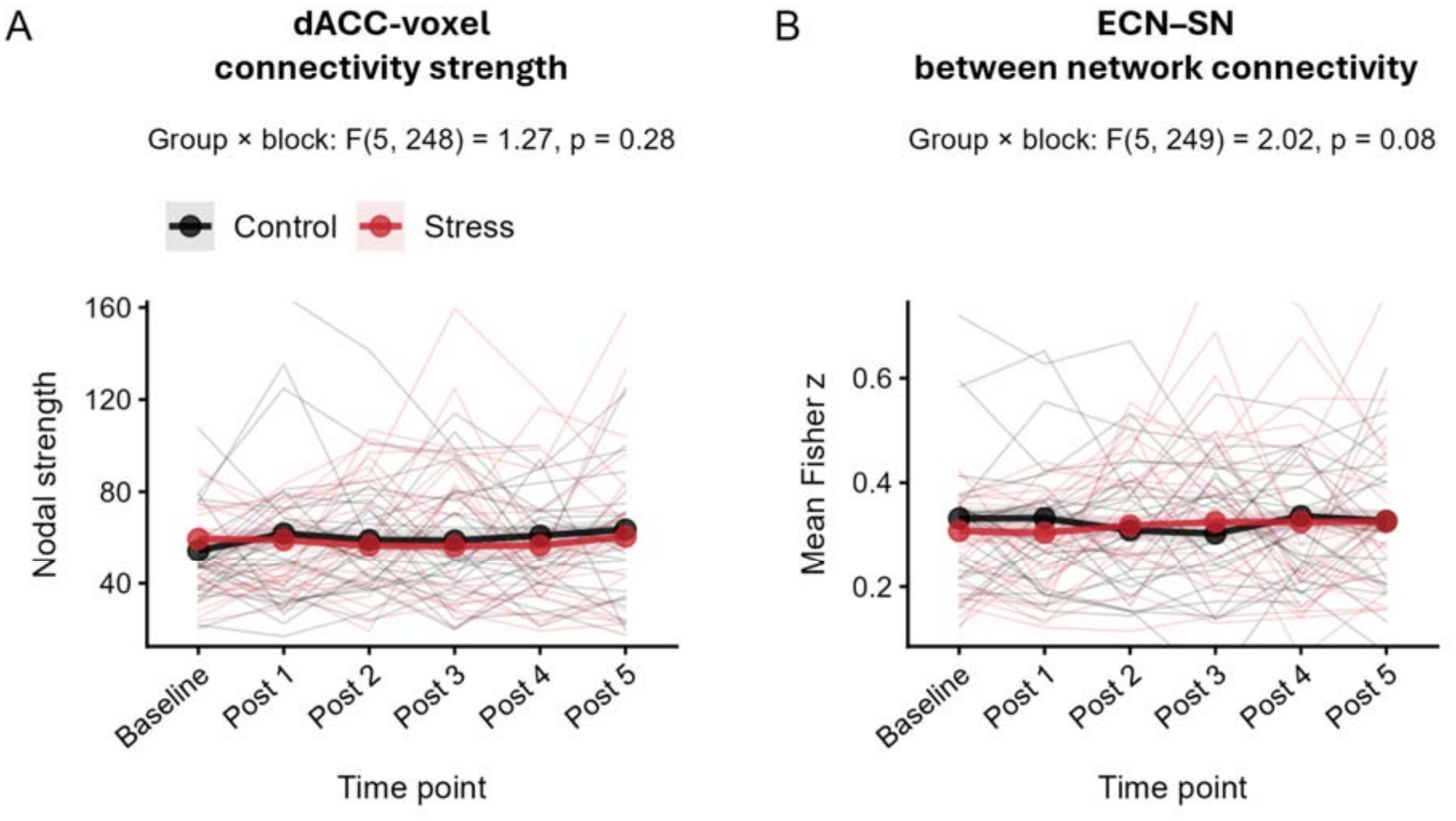
Functional connectivity outcomes. **A)** dACC-voxel connectivity strength and **B)** between-network connectivity of the executive control and salience networks (ECN–SN) at baseline and five post-induction blocks in the control (black) and stress (red) groups. Values are corrected for whole-brain connectivity. Thin lines represent individual participant trajectories; points and thick lines represent group means, and shaded areas indicate ±1 SD. Statistics show the group × time interaction from linear mixed-effects models with a participant-specific random intercept, including block-level mean framewise displacement and whole-brain strength (A) or global connectivity (B) as covariates.

Whole-brain strength, however, showed a significant group-by-time interaction (*F*(5, 250.7) = 2.29, *p* = .047 ), supporting the use of regional measures relative to whole-brain strength. At Post 3, the change from baseline was greater in the stress group than in controls (stress group, +17.84, 95% CI [9.43, 26.26]; control group, +1.36, 95% CI [−6.59, 9.31])). Global mean edge connectivity also showed a group × time interaction (*F*(5, 250.7) = 2.37, *p* = .040), with greater baseline-to-post changes in the stress group at Post 2, Post 3, and Post 5 (*p*FDR = .049, .025, and .049, respectively). As a negative-control region, occipital-lobe strength showed no group-by-time interaction (*F*(5, 250.4) = 1.22, *p* = .298; Supplementary Table 8). Finally, framewise displacement showed no group-by-time interaction (*F*(5, 250.8) = 0.61, *p* = .696 ), indicating that the connectivity results were unlikely to be explained by differential head motion. Full quality-control results are reported in Supplementary Table 8.

### Associations of physiological measures, neurometabolites and functional connectivity

At baseline, GABA, glutamate, dACC-voxel strength, ECN–SAN connectivity, HR and HRV were not associated with each other (Pearson correlations, all pFDR ≥ 0.111; Supplementary Table S9), except for a negative correlation between HR and HRV (r = −0.63, pFDR = 0.007).

We next examined associations between post-induction changes in these measures. No group interaction survived Benjamini–Hochberg false-discovery-rate correction (Figure 5, Supplementary Table S9). Models relating acute HR, acute HRV, or dynamic HRV to dynamic GABA could not be estimated reliably because insufficient participants had the required overlapping measurements, including only two participants in the stress group.

**Figure 5.**
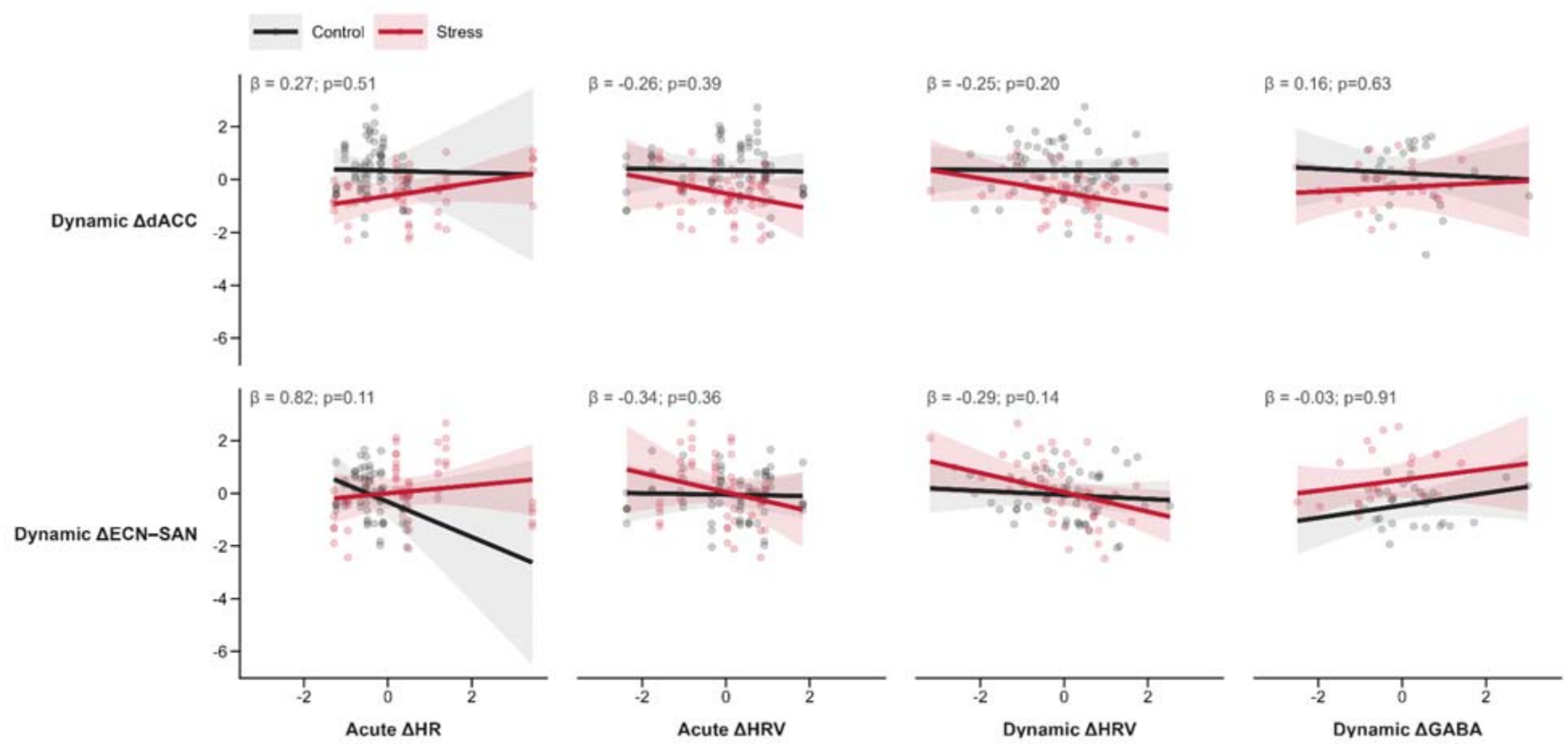
Group differences in physiological and neurochemical coupling with functional connectivity. Associations of acute changes in heart rate (ΔHR) and heart-rate variability (ΔHRV), dynamic ΔHRV, and dynamic changes in GABA/tCr (ΔGABA) with dynamic changes in dACC-voxel connectivity strength (top) and between-network ECN–SN connectivity (bottom). Acute changes were calculated as the mean during the induction minus the pre-induction baseline; dynamic changes were calculated for each post-induction block relative to baseline (Block 1). Connectivity changes were adjusted for whole-brain strength (dACC-voxel) or global connectivity (ECN–SN). Points represent participant-block observations. Lines and shaded areas show group-specific mixed-effects model predictions and 95% confidence intervals, adjusted for post-induction block and including a participant-specific random intercept. Values in each panel show the standardized predictor × group interaction coefficient (β) and uncorrected p-value. Negative coefficients indicate more negative or less positive coupling in the stress group than in the control group.

## DISCUSSION

Taken together, our findings indicate that our acute stressor increased heart rate and negative affect, alongside a temporally complex, non-monotonic alteration in dACC GABA dynamics. However, no corresponding change was observed in dACC-voxel or ECN–SN connectivity, or in their association with cardiac autonomic activity, although whole-brain connectivity increased more in the stress group. Moreover, cortisol, HRV reactivity and positive affect did not differ significantly between groups. GABA/tCr in the dACC showed a divergent trajectory over time in the stress group relative to the control group, characterized by an initial reduction and later partial recovery in the stress group relative to a more monotonic rise in the control group, whereas glutamate/tCr showed only a non-significant trend in the opposite direction. In contrast, dACC-voxel connectivity strength and between-network (ECN–SN) connectivity showed no evidence of differential change over time between groups. Coupling between physiological, neurochemical, and connectivity measures likewise did not differ between groups. Together, these results suggest that acute stress elicited a cardiovascular and affective response and modulated dACC GABA dynamics, but that corresponding network-level and cross-modal coupling changes are either smaller, more variable, or slower to emerge than our design was powered to detect.

### GABA

Following stress induction, we observed an acute decrease in dACC GABA in the stress group relative to the control group (Post1, ∼19 min after stressor onset), which returned toward baseline over the subsequent two blocks. A second decrease was observed later in the post-induction period (Post4, ∼40 min; Figure 3). Three previous MRS studies have measured GABA around an acute stressor. Hasler et al. ^14^ reported an approximately 18% lower prefrontal GABA+ (GABA plus co-edited macromolecules) during a 32-minute session that included an 8-minute threat-of-shock period than during a control session, using edited MRS at 3T. The difference was already present before the threat period, consistent with anticipatory anxiety, and persisted until ∼8 minutes after it ended. Schettino et al. ^60^ measured ACC GABA+ before and after an induction of intrusive thinking at 3T, and found a trend toward reduced GABA+ in healthy controls, with GABA+ changes being negatively associated with heart-rate changes and positively associated with HRV changes. Houtepen et al. ^15^ found no change in medial prefrontal GABA following a Trier Social Stress Test, using edited MRS at 7T with a single measurement 30 minutes after the stressor. Given this 30-minute delay, that null result does not exclude an earlier, transient GABA decrease that had resolved by the time of measurement. As such, our results are broadly consistent with the notion that these previous studies may have been sampling different phases of the same underlying dynamic response rather than reporting truly conflicting effects; repeated fMRS sampling, as in the present design, can help disentangle these temporal effects.

The second, later decrease in dACC GABA observed here (post-4; Figure 3) is more difficult to interpret. We speculate that this dip may reflect an unanticipated, secondary stress response in the stress group, triggered when the MR operator re-entered the scanner room to collect the saliva sample between the two post-stress scans. Although the operator was not the experimenter who had administered the stress induction, their return may have acted as a contextual cue associated with the procedure, leading participants in the stress group to anticipate further stressors and re-engaging the initial stress response (in line with the GABA reduction during anticipation of threat reported by Hasler et al.^14^). Notably, this GABA reduction coincides temporally with a concurrent decrease in HRV and increase in HR (Figure 2), lending circumstantial support to this interpretation, and mirroring the GABA–cardiac associations described by Schettino et al. ^60^. However, alternative accounts, including unmeasured methodological or physiological factors, cannot be ruled out.

Two, not necessarily mutually exclusive, presynaptic mechanisms could contribute to reductions in MRS-visible GABA following stress. First, reduced synthesis through glutamic acid decarboxylase (GAD), which converts glutamate to GABA and is concentrated in GABAergic presynaptic terminals, could lower the available GABA pool. Second, reduced presynaptic release could alter the balance between vesicular and non-vesicular GABA. Because vesicular GABA is largely MRS-invisible due to its very short T₂ relaxation time, changes in release may affect the contribution of extracellular GABA to the measured signal. However, MRS cannot distinguish between these mechanisms. Both possibilities are consistent with rodent literature showing that acute stress can rapidly alter GABAergic signalling in cortical and hippocampal circuits ^11,61^.

The relationship between cingulate neurochemistry and autonomic regulation is also of interest given the concurrent changes in GABA and cardiac measures observed here. Preclinical pharmacological studies have demonstrated that manipulating GABAergic and glutamatergic activity in the subgenual ACC (sgACC; area 25) can influence cardiac autonomic output: GABA-A/GABA-B agonist-induced inactivation reduced heart rate and increased HRV and cardiac vagal tone^62^, whereas glutamatergic over-activation produced the opposite effects^63^. Although the sgACC is anatomically distinct from the pregenual ACC region primarily sampled here (Brainnetome A32p), these findings highlight the broader involvement of cingulate neurochemical signalling in autonomic regulation. The pregenual ACC is itself implicated in affective and autonomic processes, providing a potentially relevant functional context for our findings. Nevertheless, given the spatial resolution of MRS, our measurements cannot be attributed exclusively to A32p or to a specific neuronal population. The relationship between GABA changes in the sampled region and cardiac autonomic responses therefore remains to be established.

### Glutamate

We observed no significant group differences in dACC glutamate, consistent with both Hasler et al. ^14^ and Houtepen et al. ^15^, who similarly reported no main effect of acute stress on glutamate. Preclinical studies, by contrast, describe comparatively consistent increases in prefrontal glutamate following acute stressors ^64–66^, although these rodent findings derive from extracellular and release measures on timescales and in compartments that tissue-level MRS may not directly index. In humans, clear acute glutamatergic responses have so far been confined to a pharmacological challenge: Zwanzger et al. ^67^ found that CCK-4–induced panic raised ACC Glx/tCr, peaking 2–10 minutes after challenge, alongside marked increases in panic scores and heart rate; baseline Glx/tCr in that study was positively correlated with maximum heart rate during the challenge.

Emerging evidence suggests that the glutamate response to psychological stressors may instead be moderated by prior stress exposure or vulnerability. Glutamate increased following the Maastricht Acute Stress Test only in participants reporting low recent perceived stress and was attenuated as perceived stress rose, with no overall main effect of stress in either healthy group ^68^. An analogous moderation was demonstrated in rhesus macaques using an observational measure of social subordination, again without a main effect on any metabolite ^69^. A comparable pattern was reported by Schettino et al. ^60^, where ACC Glx showed a marginal condition-by-group interaction following intrusive-thinking induction: participants without a pathological tendency toward intrusive thinking showed a non-significant increase, whereas those with such a tendency showed a decrease. Across these studies, the moderating variable differed (recent perceived stress, social subordination, and dispositional intrusive thinking), yet the direction is consistent, with stress-related glutamate increases confined to individuals lower in stress vulnerability. We tested this in our own data and found no association between PSS scores and dACC glutamate change (Supplementary Table S9). However, our sample was screened to exclude high perceived stress (PSS > 26), so we cannot distinguish a true absence of moderation from an effect undetectable across this restricted range.

### Functional connectivity

We found no differential change over time between groups in dACC-voxel connectivity strength and between-network (ECN–SN) connectivity, despite a clear divergence in dACC GABA over the same period. Salience-network strength, however, showed a trend-level group-by-time interaction, with a numerical increase in the stress group. Although this exploratory finding was not significant, this direction is in line with previous reports of increased salience-network connectivity at rest after stress ^70^, increased salience-network activation during demanding tasks ^71^, and salience-network cohesion tracking heart rate ^72^. Across paradigms, stress effects on the salience network have been more consistent than effects on the executive control network, which fits the absence of an executive-network effect in our data. Effects may also be strongest during the stressor itself. Hermans et al. ^28^ showed that salience-network connectivity increased within minutes of stressor onset, depending on noradrenergic activity, whereas executive-network function is suppressed under acute stress, as shown by reduced working-memory-related activity in the dorsolateral prefrontal cortex, a core executive-network region ^73^. In a model integrating these findings, stress first shifts resources toward the salience network at the cost of the executive control network, and this balance reverses as the stress response subsides ^6^. In our protocol, the first post-induction resting-state block began approximately 12 minutes after the induction ended. Our measurements therefore covered the period after the initial noradrenergic response but largely before the reversal predicted by slower glucocorticoid effects, which may explain why the salience-network increase was modest and executive-network strength was unchanged.

In contrast to the regional measures, whole-brain strength and global mean connectivity increased more in the stress group than in controls. Global changes in BOLD connectivity can arise from systemic physiological changes, such as stress-related changes in heart rate, respiration and arterial CO₂ that alter cerebral blood flow, but also from changes in arousal ^74^. Because these sources cannot be separated in our data, we analysed regional measures adjusted for whole-brain connectivity; this approach limits confounding by global physiological effects, but may also remove part of a stress-related arousal signal.

### Physiological and subjective reactivity

The pattern across our five reactivity measures is broadly consistent with findings from the SECPT and comparable acute laboratory stressors. Increases in self-reported distress and heart rate are commonly observed, while cortisol and HRV responses vary more across studies ^41,58,77^. Negative affect and heart rate showed the clearest evidence of a stress response in our sample, consistent with the rapid activation of autonomic stress responses and the comparatively delayed and variable cortisol response ^78,79^. Cortisol (increase) and HRV (decrease) reactivity changed in the expected direction, but without reaching significance. For cortisol, peak salivary responses to comparable stressors typically occur 20 to 40 minutes post stress-onset ^3,58^, a window only partially captured by our sampling schedule. Moreover, cortisol responses to the SECPT show considerable interindividual variability, with approximately 60% of participants classified as cortisol responders across pooled studies^80^. These factors may have contributed to the limited cortisol response observed in our sample, although their contribution cannot be determined directly. For HRV, the reduced usable sample limits our ability to detect an effect of the modest size reported in meta-analyses of acute stress on vagally mediated HRV ^81^. That the measures diverge in this way is itself informative: subjective, sympathetic, parasympathetic, and endocrine components of the stress response are partly dissociable.

Within the stress group, none of the reactivity measures was associated with trait-level stress vulnerability after FDR correction. The strongest, non-significant associations were between cortisol reactivity and perceived stress and SCL-90-R total score, in the direction of blunted cortisol reactivity with higher trait-level stress and symptom burden, consistent with reports of dampened HPA-axis responses in individuals with chronic stress or elevated symptom burden ^82,83^. However, our screened sample covered a restricted range of trait scores, and the HR and HRV analyses included only 11 stress participants; such associations may be nonlinear or emerge only in more vulnerable populations ^84,85^.

Several limitations constrain the interpretation of these findings. First, statistical power varied substantially across measures. HR and HRV data were affected by several factors, including gradient-related interference during scanning, participant motion, and (particularly during stress induction) reduced peripheral perfusion associated with cold exposure. This reduced our usable samples substantially, which limits our ability to detect or rule out group differences in these measures and likely contributes to the non-significant HRV reactivity effect. Second, the interleaved fMRS/fMRI acquisition required a shim solution that balanced whole-brain image quality against single-voxel spectral quality. Although overall spectral quality remained good and stable across the session, this compromise likely yielded a somewhat lower GABA fitting precision than individually optimized single-voxel shimming would have achieved, contributing to the between-subject variability in GABA fitting uncertainty and to the number of participants retained after GABA-specific quality control. The shared shim solution also constrained voxel placement: ventral medial prefrontal and pregenual cingulate regions, which are among the medial prefrontal areas most consistently associated with vagally mediated HRV, are particularly susceptible to field inhomogeneity near the frontal sinus and are difficult to shim adequately under a shared solution. However, our placement is well suited to the present question, sampling a hub of the salience network and spatially aligning the spectroscopic and connectivity analyses. At the same time, the MRS voxel extended beyond the anatomical boundaries of the dACC, so the GABA effect cannot be attributed to the dACC alone.

Several features of the study that strengthened experimental control may also limit generalizability. The sample consisted exclusively of healthy men, screened to exclude high perceived stress, and the stress and control groups were closely balanced across demographic and psychological characteristics. Moreover, participants completed a mock-scanner session, underwent an extended acclimatization period, and followed study-day restrictions intended to minimize external influences such as recent physical activity. These procedures reduced potential confounding and scanner-related anticipatory stress, thereby improving the attribution of observed effects to the experimental manipulation. At the same time, they may have produced a comparatively homogeneous and well-acclimatized cohort, potentially attenuating the group-average stress response. The present findings may therefore not generalize directly to women, clinical populations, individuals with greater stress vulnerability ^68,69^, or less controlled real-world settings.

These limitations point to several directions for future work. Acquiring high-quality HR/HRV data concurrently with interleaved fMRS/fMRI at 7T was technically demanding in this study, and a large proportion of recordings was unusable. Cardiac monitoring validated for this field strength and acquisition protocol would improve data completeness, allowing cardiac responses and their associations with neuroimaging measures to be estimated more precisely. Given the modest HRV effects reported in meta-analyses^81^, such improvements would primarily increase power to detect small effects, rather than reveal larger ones. In addition, different MRS sequence choices could improve spectral quality and yield a larger, more consistent GABA dataset. Our sLASER sequence used FOCI refocusing pulses; adopting GOIA-WURST pulses with optimized crusher schemes could offer a further improvement in spectral quality for future interleaved protocols ^86,87^. We used an unedited acquisition with an aligned basis set for GABA estimation, an approach shown to yield reliable GABA fitting in non-edited data at 7T ^88^; nonetheless, editing-based approaches such as MEGA-sLASER or SLOW could also be considered in future work, potentially offering improved GABA specificity, despite sacrificing temporal resolution ^89,90^.

### Conclusion

Using interleaved 7T fMRS–fMRI at ∼5-min resolution, we show that experimentally induced acute stress produces a rapid, transient decrease in dACC GABA, followed by a second decrease later in the post-stress period. To our knowledge, this is the first study to measure stress-induced changes in GABA and functional connectivity simultaneously, with repeated sampling up to ∼50 min after the stressor. The early decrease is consistent with previous reports of reduced prefrontal GABA after acute stress, and its return toward baseline may explain why a study measuring at a single, later time point found no change. The GABA response was not accompanied by changes in dACC-voxel or ECN–SN connectivity, and subjective, cardiac, endocrine and neural measures were not clearly associated. Together, these findings suggest that the human stress response unfolds across partly independent systems and timescales, which repeated multimodal measurements can help to capture.

## Acknowledgements

This work was supported by a Dutch Heart Foundation Innovation grant (2017T004). AS is supported by a NWO Vidi (09150172410010). EH is supported by a NWO VICI (VI.C.211.106). We acknowledge the CIBM Center for Biomedical Imaging for providing expertise. The authors used ChatGPT (OpenAI) and Claude (Anthropic) to assist with language editing and improve readability. All AI-generated suggestions were critically reviewed and revised by the authors, who take full responsibility for the final content.

