## Supplementary for "Acute stress alters dorsal anterior cingulate GABA dynamics: an interleaved 7T fMRS-fMRI study"

### **Supplements**

###### Supplementary Table 1. MRS in MRS.

###### Supplementary Table 2. Network definitions.

Supplementary Table 3. Stress parameter statistics

###### Supplementary Table 4. Correlation stress-reactivity with trait/long-term stress-vulnerability.

###### Supplementary Table 5. MRS quality metrics

###### Supplementary Table 6. MRS statistics

###### Supplementary Table 7. FC statistics

###### Supplementary Table 8. FC quality metrics and control analyses

###### Supplementary Table 9. Correlation across stress and neuroimaging measures

###### Supplementary Table 10. Experimental timing across subjects

### **Supplementary Table S1**

*Minimum Reporting Standards in MRS (MRSinMRS) checklist for the dACC fMRS acquisition (sLASER, interleaved with fMRI).*

| **Parameter** | **sLASER (interleaved)** |
| --- | --- |
| **1. Hardware** | |
| a. Field Strength | 7T |
| b. Manufacturer | Philips |
| c. Model | Achieva |
| d. RF coil | Nova 32-channel head coil |
| e. Additional hardware | N/A |
| **2. Acquisition** | |
| a. Pulse sequence | semi-LASER as part of an interleaved sequence |
| b. Volume of interest | dACC |
| c. Nominal VOI size | 18 x 18 x 25 mm |
| d. Repetition time (TR), echo time (TE) | TR/TE=3600/36 ms |
| e. Total number of acquisitions/averages | 432 |
| f. Additional sequence parameters | 3000 Hz; 1024 data points |
| g. Water suppression method | VAPOR |
| h. Shimming method | HOS-DLT (Boer et al. 2021) |
| i. Triggering or motion correction method | None |
| **3. Data analysis methods and outputs** | |
| a. Analysis software | LC model 6.3-1P |
| b. Processing steps deviating from quoted product | 0.5 ppm DKNTMN, 0.5-4.0ppm |
| c. Output measure | tCr scaled, partial volume corrected |
| d. Quantification references and assumptions | Ala, Asc, Asp, Cr, GABA, Gln, Glu, GPC, GSH, Ins, Lac, NAA, NAAG, PCh, PCr, PE, Scyllo, Ser, Tau with measured MM (Tkac et al. 2009) |
| **4. Data quality** | |
| a. Reported variables | FWHM, CRLB, SNR |
| b. Data exclusion criteria | SNR < 30, FWHM > 0.05 ppm, %SD > 40% |
| c Quality measures of post processing model fitting | CRLB, FWHM |
| d. Sample spectrum | Figure 3 |

**Supplementary Table S2. Network definitions.**

*Salience-network (SN) and executive-control-network (ECN) nodes follow the anatomical model of Hermans et al. (2014, Fig. 2). Each node was assigned to the Brainnetome parcels (Fan et al., 2016) at its location; thalamic parcels were chosen at the peak coordinates of the stress-sensitive network in Hermans et al. (2011). A parcel was retained only if it had adequate signal (≥ 50% of voxels passing the tSNR and grey-matter criteria) in at least 90% of participants; if one hemisphere failed, its homologue was removed as well. This excluded the amygdala and ventral anterior insula, which lie in regions of susceptibility-related signal loss at 7T. The fMRS region (A32p) was analysed separately and is not part of either network.*

| **Network** | **Node (Hermans et al., 2014)** | **Brainnetome parcels (left/right)** | **Included** |
| --- | --- | --- | --- |
| SN | Dorsal anterior cingulate cortex | A24cd (183/184) | Yes |
|  | Anterior insula | dIa (167/168) | Yes |
|  |  | vIa (165/166) | No, signal loss |
|  | Amygdala | mAmyg (211/212), lAmyg (213/214) | No, signal loss |
|  | Temporoparietal junction | A40rv (145/146) | Yes |
|  | Inferotemporal cortex | A37vl (97/98) | Yes |
|  | Thalamus | mPFtha (231/232), lPFtha (245/246) | Yes |
|  | Ventral striatum | NAC (223/224) | Yes |
| ECN | Dorsolateral prefrontal cortex | A9/46d (15/16), A46 (19/20), A9/46v (21/22) | Yes |
|  | Frontal eye fields | A6dl (7/8) | Yes |
|  | Dorsomedial prefrontal cortex | A8m (1/2) | Yes |
|  | Dorsal posterior parietal cortex | A7ip (133/134), A40rd (139/140) | Yes |
| fMRS region | dACC voxel | A32p (179/180) | Yes |

**Supplementary Table S3**

### *Baseline-adjusted group differences from ANCOVA. The outcome was the post-intervention peak for cortisol and affect and the intervention-window summary for HR and HRV. The adjusted difference for HR is expressed in bpm.*

| **Measure** | **N (stress/control)** | **Stress (M)** | **Control (M)** | **Adjusted diff** | **t** | **p** | **p (FDR)** | **Adjusted d [95% CI]** | **Baseline coef (p)** |
| --- | --- | --- | --- | --- | --- | --- | --- | --- | --- |
| **cortisol** | 24/26 | 5.52 | 3.73 | 1.743 | 1.67 | 0.101 | 0.169 | 0.47 [-0.10, 1.03] | 0.18 (p = 0.427) |
| **HR** | 11/14 | 79.69 | 68.61 | 5.785 | 3.44 | **0.002** | **0.006** | 0.66 [0.26, 1.06] | 0.83 (p < 0.001) |
| **HRV** | 11/14 | -50.26 | -62.67 | 3.931 | 0.64 | 0.527 | 0.527 | 0.20 [-0.45, 0.86] | 0.64 (p < 0.001) |
| **PANAS_neg** | 28/28 | 13.79 | 11.61 | 3.083 | 4.28 | **< 0.001** | **< 0.001** | 0.79 [0.42, 1.16] | 0.89 (p < 0.001) |
| **PANAS_pos** | 28/28 | -32.82 | -29.96 | -0.698 | -0.69 | 0.494 | 0.527 | -0.10 [-0.39, 0.19] | 1.06 (p < 0.001) |

### **Supplementary Table S4**

*Spearman correlations between stress reactivity (baseline-to-peak) and trait/long-term stress-vulnerability questionnaires, per group. FDR-corrected (Benjamini-Hochberg) across 20 tests. No correlation survived FDR correction.*

| **Measure** | **Group** | **Questionnaire** | **N** | **rₛ** | **p** | **p (FDR)** |
| --- | --- | --- | --- | --- | --- | --- |
| Cortisol | Control | SCL_total | 26 | −0.11 | 0.594 | 0.824 |
|  | Control | PSS | 26 | −0.14 | 0.485 | 0.746 |
|  | Control | BDI | 26 | −0.17 | 0.393 | 0.714 |
|  | Control | STAI-T | 26 | −0.09 | 0.647 | 0.824 |
|  | Stress | SCL_total | 24 | −0.40 | 0.051 | 0.424 |
|  | Stress | PSS | 24 | −0.38 | 0.064 | 0.424 |
|  | Stress | BDI | 24 | −0.21 | 0.329 | 0.814 |
|  | Stress | STAI-T | 24 | −0.30 | 0.153 | 0.640 |
| PANAS_neg | Control | SCL_total | 28 | −0.48 | 0.010 | 0.195 |
|  | Control | PSS | 28 | −0.22 | 0.256 | 0.570 |
|  | Control | BDI | 28 | −0.28 | 0.156 | 0.570 |
|  | Control | STAI-T | 28 | −0.31 | 0.112 | 0.568 |
|  | Stress | SCL_total | 28 | 0.16 | 0.402 | 0.814 |
|  | Stress | PSS | 28 | 0.02 | 0.931 | 0.968 |
|  | Stress | BDI | 28 | 0.22 | 0.256 | 0.731 |
|  | Stress | STAI-T | 28 | 0.26 | 0.189 | 0.640 |
| HR | Control | SCL_total | 14 | −0.57 | 0.033 | 0.334 |
|  | Control | PSS | 14 | −0.07 | 0.811 | 0.901 |
|  | Control | BDI | 14 | −0.22 | 0.459 | 0.746 |
|  | Control | STAI-T | 14 | −0.29 | 0.309 | 0.619 |
|  | Stress | SCL_total | 11 | −0.05 | 0.894 | 0.968 |
|  | Stress | PSS | 11 | −0.01 | 0.968 | 0.968 |
|  | Stress | BDI | 11 | −0.13 | 0.696 | 0.968 |
|  | Stress | STAI-T | 11 | −0.17 | 0.607 | 0.934 |
| HRV | Control | SCL_total | 14 | −0.34 | 0.236 | 0.570 |
|  | Control | PSS | 14 | −0.34 | 0.241 | 0.570 |
|  | Control | BDI | 14 | −0.13 | 0.659 | 0.824 |
|  | Control | STAI-T | 14 | −0.36 | 0.207 | 0.570 |
|  | Stress | SCL_total | 11 | 0.21 | 0.527 | 0.934 |
|  | Stress | PSS | 11 | −0.04 | 0.904 | 0.968 |
|  | Stress | BDI | 11 | 0.18 | 0.594 | 0.934 |
|  | Stress | STAI-T | 11 | 0.11 | 0.757 | 0.968 |
| PANAS_pos | Control | SCL_total | 28 | −0.02 | 0.907 | 0.943 |
|  | Control | PSS | 28 | 0.01 | 0.943 | 0.943 |
|  | Control | BDI | 28 | 0.05 | 0.794 | 0.901 |
|  | Control | STAI-T | 28 | 0.31 | 0.114 | 0.568 |
|  | Stress | SCL_total | 28 | 0.25 | 0.192 | 0.640 |
|  | Stress | PSS | 28 | 0.16 | 0.407 | 0.814 |
|  | Stress | BDI | 28 | 0.36 | 0.058 | 0.424 |
|  | Stress | STAI-T | 28 | −0.04 | 0.846 | 0.968 |

**Supplementary Table S5**

### *Descriptive statistics for MRS quality metrics by group and block.*

| **Measure** | **Group** | **Block** | **N** | **Mean** | **SD** | **95% CI lower** | **95% CI upper** |
| --- | --- | --- | --- | --- | --- | --- | --- |
| FWHM | Control | Baseline | 26 | 0.037 | 0.004 | 0.035 | 0.038 |
| FWHM | Control | Post 1 | 27 | 0.036 | 0.003 | 0.035 | 0.037 |
| FWHM | Control | Post 2 | 28 | 0.037 | 0.004 | 0.035 | 0.038 |
| FWHM | Control | Post 3 | 27 | 0.037 | 0.004 | 0.035 | 0.038 |
| FWHM | Control | Post 4 | 27 | 0.036 | 0.004 | 0.034 | 0.038 |
| FWHM | Control | Post 5 | 26 | 0.035 | 0.004 | 0.033 | 0.037 |
| FWHM | Stress | Baseline | 23 | 0.035 | 0.004 | 0.033 | 0.037 |
| FWHM | Stress | Post 1 | 24 | 0.037 | 0.005 | 0.034 | 0.039 |
| FWHM | Stress | Post 2 | 21 | 0.036 | 0.005 | 0.034 | 0.038 |
| FWHM | Stress | Post 3 | 22 | 0.037 | 0.004 | 0.035 | 0.038 |
| FWHM | Stress | Post 4 | 23 | 0.035 | 0.005 | 0.033 | 0.037 |
| FWHM | Stress | Post 5 | 22 | 0.036 | 0.005 | 0.034 | 0.038 |
| GABA_SD | Control | Baseline | 11 | 22.273 | 3.133 | 20.168 | 24.378 |
| GABA_SD | Control | Post 1 | 16 | 20.500 | 3.795 | 18.478 | 22.522 |
| GABA_SD | Control | Post 2 | 12 | 21.417 | 5.035 | 18.217 | 24.616 |
| GABA_SD | Control | Post 3 | 14 | 21.786 | 4.660 | 19.095 | 24.477 |
| GABA_SD | Control | Post 4 | 14 | 21.500 | 4.784 | 18.738 | 24.262 |
| GABA_SD | Control | Post 5 | 10 | 21.300 | 5.716 | 17.211 | 25.389 |
| GABA_SD | Stress | Baseline | 10 | 22.300 | 2.710 | 20.361 | 24.239 |
| GABA_SD | Stress | Post 1 | 8 | 25.750 | 3.412 | 22.897 | 28.603 |
| GABA_SD | Stress | Post 2 | 8 | 23.625 | 1.923 | 22.018 | 25.232 |
| GABA_SD | Stress | Post 3 | 6 | 22.000 | 4.336 | 17.450 | 26.550 |
| GABA_SD | Stress | Post 4 | 7 | 25.286 | 3.498 | 22.050 | 28.521 |
| GABA_SD | Stress | Post 5 | 10 | 24.200 | 3.553 | 21.658 | 26.742 |
| Glu_SD | Control | Baseline | 26 | 2.462 | 0.508 | 2.256 | 2.667 |
| Glu_SD | Control | Post 1 | 27 | 2.333 | 0.480 | 2.143 | 2.523 |
| Glu_SD | Control | Post 2 | 28 | 2.429 | 0.504 | 2.233 | 2.624 |
| Glu_SD | Control | Post 3 | 27 | 2.407 | 0.501 | 2.209 | 2.605 |
| Glu_SD | Control | Post 4 | 27 | 2.259 | 0.447 | 2.083 | 2.436 |
| Glu_SD | Control | Post 5 | 26 | 2.346 | 0.485 | 2.150 | 2.542 |
| Glu_SD | Stress | Baseline | 23 | 2.478 | 0.511 | 2.257 | 2.699 |
| Glu_SD | Stress | Post 1 | 24 | 2.500 | 0.511 | 2.284 | 2.716 |
| Glu_SD | Stress | Post 2 | 21 | 2.333 | 0.483 | 2.113 | 2.553 |
| Glu_SD | Stress | Post 3 | 22 | 2.636 | 0.492 | 2.418 | 2.855 |
| Glu_SD | Stress | Post 4 | 23 | 2.565 | 0.507 | 2.346 | 2.784 |
| Glu_SD | Stress | Post 5 | 22 | 2.545 | 0.510 | 2.319 | 2.771 |
| SNR | Control | Baseline | 26 | 39.385 | 5.285 | 37.250 | 41.519 |
| SNR | Control | Post 1 | 27 | 42.259 | 5.310 | 40.159 | 44.360 |
| SNR | Control | Post 2 | 28 | 39.750 | 4.735 | 37.914 | 41.586 |
| SNR | Control | Post 3 | 27 | 40.815 | 5.378 | 38.687 | 42.942 |
| SNR | Control | Post 4 | 27 | 42.000 | 4.715 | 40.135 | 43.865 |
| SNR | Control | Post 5 | 26 | 40.731 | 5.575 | 38.479 | 42.983 |
| SNR | Stress | Baseline | 23 | 40.696 | 4.986 | 38.540 | 42.852 |
| SNR | Stress | Post 1 | 24 | 39.667 | 3.996 | 37.979 | 41.354 |
| SNR | Stress | Post 2 | 21 | 40.381 | 4.822 | 38.186 | 42.576 |
| SNR | Stress | Post 3 | 22 | 39.273 | 5.202 | 36.966 | 41.579 |
| SNR | Stress | Post 4 | 23 | 38.261 | 5.145 | 36.036 | 40.486 |
| SNR | Stress | Post 5 | 22 | 39.955 | 5.205 | 37.647 | 42.262 |

### **Supplementary Table S6**

### *dACC GABA/tCr and Glu/tCr concentrations by group and block, with linear mixed-effects group × block interaction tests and post-hoc group contrasts (Benjamini-Hochberg corrected) at each block.*

| **Metabolite** | **Group** | **Block** | **N** | **Mean [95% CI]** | **Post-hoc (Stress vs Control)** |
| --- | --- | --- | --- | --- | --- |
| *GABA/tCr — Group × Block interaction: F(5, 100) = 2.96, p = 0.02* | | | | | |
|  | Control | Baseline | 11 | 0.211 [0.190, 0.232] | *Stress - Control: estimate = 0.022, p(BH) = 0.19* |
|  | Control | Post 1 | 16 | 0.230 [0.207, 0.253] | Stress - Control: estimate = -0.037, p(BH) = 0.02 |
|  | Control | Post 2 | 12 | 0.227 [0.196, 0.258] | *Stress - Control: estimate = -0.017, p(BH) = 0.33* |
|  | Control | Post 3 | 13 | 0.215 [0.192, 0.238] | *Stress - Control: estimate = 0.012, p(BH) = 0.50* |
|  | Control | Post 4 | 14 | 0.223 [0.191, 0.254] | *Stress - Control: estimate = -0.023, p(BH) = 0.18* |
|  | Control | Post 5 | 10 | 0.227 [0.187, 0.267] | *Stress - Control: estimate = -0.025, p(BH) = 0.13* |
|  | Stress | Baseline | 10 | 0.215 [0.197, 0.233] |  |
|  | Stress | Post 1 | 8 | 0.188 [0.159, 0.217] |  |
|  | Stress | Post 2 | 8 | 0.205 [0.187, 0.222] |  |
|  | Stress | Post 3 | 6 | 0.222 [0.174, 0.271] |  |
|  | Stress | Post 4 | 7 | 0.192 [0.158, 0.226] |  |
|  | Stress | Post 5 | 10 | 0.197 [0.171, 0.224] |  |
| *Glu/tCr — Group × Block interaction: F(5, 244) = 2.05, p = 0.07* | | | | | |
|  | Control | Baseline | 26 | 1.481 [1.439, 1.523] | *Not performed: interaction not significant* |
|  | Control | Post 1 | 27 | 1.484 [1.438, 1.531] |  |
|  | Control | Post 2 | 28 | 1.479 [1.437, 1.520] |  |
|  | Control | Post 3 | 27 | 1.499 [1.460, 1.538] |  |
|  | Control | Post 4 | 27 | 1.509 [1.462, 1.555] |  |
|  | Control | Post 5 | 26 | 1.500 [1.459, 1.542] |  |
|  | Stress | Baseline | 23 | 1.530 [1.493, 1.567] |  |
|  | Stress | Post 1 | 24 | 1.522 [1.489, 1.555] |  |
|  | Stress | Post 2 | 21 | 1.521 [1.485, 1.557] |  |
|  | Stress | Post 3 | 22 | 1.509 [1.467, 1.552] |  |
|  | Stress | Post 4 | 23 | 1.523 [1.484, 1.562] |  |
|  | Stress | Post 5 | 22 | 1.524 [1.485, 1.563] |  |

### **Supplementary Table S7**

### *Covariate-adjusted estimated marginal means (95% confidence intervals) and group × block tests for connectivity outcomes. Models included mean blockwise FD and either whole-brain strength (dACC, ECN, and salience-network strength) or global mean edge connectivity (ECN–SAN connectivity).*

| **Outcome** | **Group** | **Block** | **N** | **Estimated marginal mean [95% CI]** | **Post-hoc** |
| --- | --- | --- | --- | --- | --- |
| *dACC-voxel strength — Group × Block interaction: F(5, 248.3) = 1.27, p = 0.276* | | | | | |
|  | Control | Baseline | 28 | 54.419 [49.640, 59.198] | *Not performed: interaction not significant* |
|  | Control | Post 1 | 28 | 61.886 [57.145, 66.628] |  |
|  | Control | Post 2 | 28 | 59.029 [54.335, 63.722] |  |
|  | Control | Post 3 | 28 | 58.833 [54.128, 63.539] |  |
|  | Control | Post 4 | 28 | 60.936 [56.229, 65.643] |  |
|  | Control | Post 5 | 25 | 63.573 [58.654, 68.492] |  |
|  | Stress | Baseline | 25 | 59.500 [54.475, 64.525] |  |
|  | Stress | Post 1 | 25 | 59.023 [54.040, 64.006] |  |
|  | Stress | Post 2 | 24 | 56.617 [51.524, 61.710] |  |
|  | Stress | Post 3 | 25 | 56.329 [51.193, 61.465] |  |
|  | Stress | Post 4 | 25 | 56.717 [51.741, 61.694] |  |
|  | Stress | Post 5 | 25 | 60.547 [55.515, 65.579] |  |
| *Executive-network strength — Group × Block interaction: F(5, 250.0) = 0.62, p = 0.682* | | | | | |
|  | Control | Baseline | 28 | 71.460 [69.303, 73.618] | *Not performed: interaction not significant* |
|  | Control | Post 1 | 28 | 71.576 [69.435, 73.716] |  |
|  | Control | Post 2 | 28 | 69.790 [67.671, 71.909] |  |
|  | Control | Post 3 | 28 | 70.336 [68.212, 72.460] |  |
|  | Control | Post 4 | 28 | 72.165 [70.041, 74.290] |  |
|  | Control | Post 5 | 25 | 72.663 [70.440, 74.886] |  |
|  | Stress | Baseline | 25 | 72.036 [69.768, 74.304] |  |
|  | Stress | Post 1 | 25 | 70.135 [67.886, 72.385] |  |
|  | Stress | Post 2 | 24 | 71.040 [68.740, 73.340] |  |
|  | Stress | Post 3 | 25 | 72.053 [69.734, 74.371] |  |
|  | Stress | Post 4 | 25 | 72.771 [70.524, 75.017] |  |
|  | Stress | Post 5 | 25 | 73.198 [70.926, 75.469] |  |
| *Salience-network strength — Group × Block interaction: F(5, 251.7) = 1.96, p = 0.086* | | | | | |
|  | Control | Baseline | 28 | 63.357 [61.306, 65.408] | *Not performed: interaction not significant* |
|  | Control | Post 1 | 28 | 63.375 [61.340, 65.410] |  |
|  | Control | Post 2 | 28 | 62.019 [60.005, 64.034] |  |
|  | Control | Post 3 | 28 | 60.493 [58.474, 62.513] |  |
|  | Control | Post 4 | 28 | 62.213 [60.193, 64.233] |  |
|  | Control | Post 5 | 25 | 60.922 [58.804, 63.040] |  |
|  | Stress | Baseline | 25 | 60.564 [58.407, 62.721] |  |
|  | Stress | Post 1 | 25 | 62.385 [60.247, 64.524] |  |
|  | Stress | Post 2 | 24 | 61.765 [59.577, 63.953] |  |
|  | Stress | Post 3 | 25 | 62.045 [59.841, 64.249] |  |
|  | Stress | Post 4 | 25 | 63.588 [61.452, 65.724] |  |
|  | Stress | Post 5 | 25 | 63.096 [60.937, 65.255] |  |
| *Between network ECN-SN connectivity — Group × Block interaction: F(5, 249.0) = 2.02, p = 0.077* | | | | | |
|  | Control | Baseline | 28 | 0.332 [0.310, 0.353] |  |
|  | Control | Post 1 | 28 | 0.332 [0.311, 0.353] |  |
|  | Control | Post 2 | 28 | 0.309 [0.288, 0.330] |  |
|  | Control | Post 3 | 28 | 0.303 [0.282, 0.324] |  |
|  | Control | Post 4 | 28 | 0.336 [0.315, 0.357] |  |
|  | Control | Post 5 | 25 | 0.327 [0.305, 0.349] |  |
|  | Stress | Baseline | 25 | 0.308 [0.285, 0.330] |  |
|  | Stress | Post 1 | 25 | 0.304 [0.282, 0.327] |  |
|  | Stress | Post 2 | 24 | 0.318 [0.295, 0.341] |  |
|  | Stress | Post 3 | 25 | 0.325 [0.302, 0.348] |  |
|  | Stress | Post 4 | 25 | 0.325 [0.302, 0.347] |  |
|  | Stress | Post 5 | 25 | 0.325 [0.303, 0.348] |  |

### **Supplementary Table S8**

### *Estimated marginal means (95% confidence intervals) and group × block tests for mean framewise displacement, occipital-lobe strength, whole-brain strength, and global mean edge connectivity. The occipital model included FD and whole-brain strength as covariates. Models for the other three outcomes included group, block, their interaction, and a participant-specific random intercept.*

| **Block** | **Control** | | **Stress** | |
| --- | --- | --- | --- | --- |
|  | **N** | **Estimated marginal mean [95% CI]** | **N** | **Estimated marginal mean [95% CI]** |
| ***Mean framewise displacement (FD) — Group × Block interaction: F(5, 250.7) = 0.61, p = .696*** | | | | |
| Baseline | 28 | 0.144 [0.112, 0.177] | 25 | 0.158 [0.124, 0.192] |
| Post 1 | 28 | 0.155 [0.122, 0.187] | 25 | 0.185 [0.151, 0.219] |
| Post 2 | 28 | 0.197 [0.164, 0.229] | 24 | 0.221 [0.186, 0.255] |
| Post 3 | 28 | 0.209 [0.177, 0.241] | 25 | 0.253 [0.219, 0.287] |
| Post 4 | 28 | 0.172 [0.139, 0.204] | 25 | 0.201 [0.167, 0.235] |
| Post 5 | 25 | 0.188 [0.155, 0.221] | 25 | 0.232 [0.198, 0.267] |
| ***Occipital-lobe strength — Group × Block interaction: F(5, 250.4) = 1.22, p = .298*** | | | | |
| Baseline | 28 | 78.837 [75.526, 82.148] | 25 | 75.687 [72.205, 79.169] |
| Post 1 | 28 | 77.348 [74.062, 80.634] | 25 | 78.583 [75.130, 82.036] |
| Post 2 | 28 | 78.892 [75.639, 82.145] | 24 | 76.756 [73.230, 80.282] |
| Post 3 | 28 | 74.857 [71.595, 78.118] | 25 | 76.464 [72.906, 80.023] |
| Post 4 | 28 | 74.546 [71.284, 77.809] | 25 | 74.425 [70.976, 77.874] |
| Post 5 | 25 | 78.366 [74.966, 81.765] | 25 | 74.928 [71.441, 78.415] |
| ***Whole-brain strength — Group × Block interaction: F(5, 250.8) = 2.29, p = .047*** | | | | |
| Baseline | 28 | 62.767 [54.981, 70.553] | 25 | 55.176 [46.936, 63.416] |
| Post 1 | 28 | 61.013 [53.227, 68.799] | 25 | 57.134 [48.894, 65.374] |
| Post 2 | 28 | 63.570 [55.784, 71.356] | 24 | 68.805 [60.463, 77.147] |
| Post 3 | 28 | 64.128 [56.342, 71.914] | 25 | 73.020 [64.780, 81.260] |
| Post 4 | 28 | 60.496 [52.710, 68.282] | 25 | 59.832 [51.592, 68.072] |
| Post 5 | 25 | 61.258 [53.197, 69.318] | 25 | 66.578 [58.338, 74.818] |
| ***Global mean edge connectivity (mean Fisher z) — Group × Block interaction: F(5, 250.8) = 2.37, p = .040*** | | | | |
| Baseline | 28 | 0.273 [0.231, 0.315] | 25 | 0.230 [0.186, 0.274] |
| Post 1 | 28 | 0.262 [0.220, 0.304] | 25 | 0.242 [0.198, 0.286] |
| Post 2 | 28 | 0.276 [0.234, 0.318] | 24 | 0.305 [0.260, 0.349] |
| Post 3 | 28 | 0.282 [0.241, 0.324] | 25 | 0.329 [0.284, 0.373] |
| Post 4 | 28 | 0.261 [0.220, 0.303] | 25 | 0.251 [0.206, 0.295] |
| Post 5 | 25 | 0.264 [0.221, 0.308] | 25 | 0.292 [0.247, 0.336] |

### **Supplementary Table S9**

*Associations between change in stress parameters and change in neuroimaging parameters.*

| **Predictor** | **Outcome** | **N observations** | **N participants (control/stress)** | **Group × predictor interaction** | **p (BH-FDR)** | **Control slope** | **Stress slope** |
| --- | --- | --- | --- | --- | --- | --- | --- |
| *Acute Δ HR* | *Dynamic Δ GABA* | *19* | *6 (4/2)* | *Not estimable¹* | *—* | *—* | *—* |
| Acute Δ HR | Dynamic Δ dACC | 120 | 24 (14/10) | *β = 0.27, 95% CI [−0.57, 1.12], t(24.0) = 0.67, p = .511* | *.682* | β = −0.04, 95% CI [−0.82, 0.73], p = .913 | β = 0.23, 95% CI [−0.10, 0.56], p = .164 |
| Acute Δ HR | Dynamic Δ ECN–SN | 119 | 24 (14/10) | *β = 0.82, 95% CI [−0.19, 1.82], t(24.0) = 1.68, p = .106* | *.530* | β = −0.67, 95% CI [−1.59, 0.26], p = .149 | β = 0.15, 95% CI [−0.25, 0.55], p = .444 |
| *Acute Δ HRV* | *Dynamic Δ GABA* | *19* | *6 (4/2)* | *Not estimable¹* | *—* | *—* | *—* |
| Acute Δ HRV | Dynamic Δ dACC | 120 | 24 (14/10) | *β = −0.26, 95% CI [−0.88, 0.36], t(24.0) = −0.88, p = .390* | *.624* | β = −0.03, 95% CI [−0.35, 0.29], p = .863 | β = −0.29, 95% CI [−0.82, 0.24], p = .270 |
| Acute Δ HRV | Dynamic Δ ECN–SN | 119 | 24 (14/10) | *β = −0.34, 95% CI [−1.08, 0.41], t(24.0) = −0.93, p = .361* | *.624* | β = −0.03, 95% CI [−0.41, 0.36], p = .891 | β = −0.36, 95% CI [−1.00, 0.28], p = .253 |
| *Dynamic Δ HRV* | *Dynamic Δ GABA* | *17* | *6 (4/2)* | *Not estimable¹* | *—* | *—* | *—* |
| Dynamic Δ HRV | Dynamic Δ dACC | 107 | 24 (14/10) | *β = −0.25, 95% CI [−0.64, 0.13], t(99.5) = −1.29, p = .199* | *.530* | β = −0.01, 95% CI [−0.25, 0.23], p = .958 | β = −0.26, 95% CI [−0.58, 0.06], p = .112 |
| Dynamic Δ HRV | Dynamic Δ ECN–SN | 106 | 24 (14/10) | *β = −0.29, 95% CI [−0.68, 0.10], t(102.8) = −1.47, p = .144* | *.530* | β = −0.08, 95% CI [−0.32, 0.17], p = .528 | β = −0.37, 95% CI [−0.69, −0.05], p = .026 |
| Dynamic Δ GABA | Dynamic Δ dACC | 51 | 16 (9/7) | *β = 0.16, 95% CI [−0.50, 0.81], t(44.4) = 0.49, p = .630* | *.720* | β = −0.08, 95% CI [−0.51, 0.34], p = .698 | β = 0.07, 95% CI [−0.41, 0.56], p = .756 |
| Dynamic Δ GABA | Dynamic Δ ECN–SN | 50 | 16 (9/7) | *β = −0.03, 95% CI [−0.60, 0.54], t(45.7) = −0.11, p = .915* | *.915* | β = 0.24, 95% CI [−0.14, 0.61], p = .209 | β = 0.20, 95% CI [−0.21, 0.62], p = .328 |
| Baseline PSS | Δ GABA | 53 | 16 (9/7) | *β = 0.14, 95% CI [−0.96, 1.23], t(16.1) = 0.26, p = .795* | *.796* | β = −0.27, 95% CI [−1.20, 0.66], p = .547 | β = −0.14, 95% CI [−0.97, 0.69], p = .733 |
| Baseline PSS | Δ Glu | 235 | 49 (26/23) | *β = −0.06, 95% CI [−0.52, 0.40], t(49.1) = −0.26, p = .796* | *.796* | β = −0.02, 95% CI [−0.36, 0.31], p = .900 | β = −0.08, 95% CI [−0.43, 0.27], p = .642 |
| Baseline HR | Baseline HRV | 28 | 28 (17/11) | *Pooled r = −0.63, 95% CI [−0.81, −0.34], p < .001* | *.007* | — | — |
| Baseline HR | Baseline GABA | 8 | 8 (4/4) | *Pooled r = 0.61, 95% CI [−0.16, 0.92], p = .107* | *.282* | — | — |
| Baseline HR | Baseline Glx | 21 | 21 (12/9) | *Pooled r = −0.10, 95% CI [−0.51, 0.35], p = .676* | *.810* | — | — |
| Baseline HR | Baseline dACC | 24 | 24 (14/10) | *Pooled r = −0.06, 95% CI [−0.46, 0.35], p = .771* | *.810* | — | — |
| Baseline HR | Baseline ECN–SN | 24 | 24 (14/10) | *Pooled r = −0.20, 95% CI [−0.56, 0.22], p = .347* | *.607* | — | — |
| Baseline HR | Baseline cortisol | 24 | 24 (15/9) | *Pooled r = 0.27, 95% CI [−0.15, 0.61], p = .196* | *.456* | — | — |
| Baseline HRV | Baseline GABA | 8 | 8 (4/4) | *Pooled r = −0.65, 95% CI [−0.93, 0.10], p = .081* | *.282* | — | — |
| Baseline HRV | Baseline Glx | 21 | 21 (12/9) | *Pooled r = 0.54, 95% CI [0.15, 0.79], p = .011* | *.111* | — | — |
| Baseline HRV | Baseline dACC | 24 | 24 (14/10) | *Pooled r = −0.17, 95% CI [−0.54, 0.25], p = .426* | *.639* | — | — |
| Baseline HRV | Baseline ECN–SN | 24 | 24 (14/10) | *Pooled r = 0.08, 95% CI [−0.33, 0.47], p = .696* | *.810* | — | — |
| Baseline HRV | Baseline cortisol | 24 | 24 (15/9) | *Pooled r = −0.18, 95% CI [−0.54, 0.25], p = .414* | *.639* | — | — |
| Baseline GABA | Baseline Glx | 21 | 21 (11/10) | *Pooled r = −0.08, 95% CI [−0.50, 0.36], p = .718* | *.810* | — | — |
| Baseline GABA | Baseline dACC | 20 | 20 (11/9) | *Pooled r = −0.07, 95% CI [−0.50, 0.38], p = .758* | *.810* | — | — |
| Baseline GABA | Baseline ECN–SN | 20 | 20 (11/9) | *Pooled r = 0.44, 95% CI [0.001, 0.74], p = .050* | *.264* | — | — |
| Baseline GABA | Baseline cortisol | 19 | 19 (11/8) | *Pooled r = 0.08, 95% CI [−0.39, 0.51], p = .755* | *.810* | — | — |
| Baseline Glx | Baseline dACC | 47 | 47 (26/21) | *Pooled r = −0.17, 95% CI [−0.43, 0.13], p = .261* | *.498* | — | — |
| Baseline Glx | Baseline ECN–SN | 47 | 47 (26/21) | *Pooled r = −0.25, 95% CI [−0.50, 0.04], p = .089* | *.282* | — | — |
| Baseline Glx | Baseline cortisol | 45 | 45 (24/21) | *Pooled r = −0.03, 95% CI [−0.32, 0.27], p = .845* | *.845* | — | — |
| Baseline dACC | Baseline ECN–SN | 53 | 53 (28/25) | *Pooled r = 0.23, 95% CI [−0.04, 0.47], p = .096* | *.282* | — | — |
| Baseline dACC | Baseline cortisol | 49 | 49 (26/23) | *Pooled r = 0.17, 95% CI [−0.12, 0.43], p = .253* | *.498* | — | — |
| Baseline ECN–SAN | Baseline cortisol | 49 | 49 (26/23) | *Pooled r = 0.28, 95% CI [0.001, 0.52], p = .049* | *.264* | — | — |

### **Supplementary Table S10**

*Timing in minutes relative to intervention onset. Baseline, Post 1, and Post 4 use the logged preS, postS, and postS2 timestamps. The logs provide a single timestamp per run and do not independently identify the start and midpoint of each analysis window. Post 2 and Post 3 were estimated as 80 and 160 acquisition cycles after Post 1, respectively, and Post 5 as 80 cycles after Post 4 (5 s per cycle). Cortisol and PANAS times are from the measurement logs.*

| **Measure** | **Timepoint** | **Aligned block** | **Mean minute** | **95% CI** | **SD** |
| --- | --- | --- | --- | --- | --- |
| Cortisol | Cortisol 1 | 0 | -51.0 | [-53.9, -48.1] | 10.7 |
| PANAS | PANAS 1 | 0 | -51.0 | [-53.9, -48.1] | 10.7 |
| Cortisol | Cortisol 2 | 1 | -25.6 | [-26.6, -24.6] | 3.7 |
| PANAS | PANAS 2 | 1 | -25.6 | [-26.6, -24.6] | 3.7 |
| fMRS | Baseline | 1 | -9.9 | [-10.6, -9.2] | 2.4 |
| fMRI | Baseline | 1 | -9.9 | [-10.6, -9.2] | 2.4 |
| HR | Baseline | 1 | -9.9 | [-10.6, -9.2] | 2.4 |
| HR | Intervention average | Intervention | 3.6 | [3.5, 3.7] | 0.3 |
| Cortisol | Cortisol 3 | 2 | 7.1 | [7.0, 7.3] | 0.6 |
| PANAS | PANAS 3 | 2 | 7.1 | [7.0, 7.3] | 0.6 |
| fMRS | Post 1 | 2 | 19.1 | [18.4, 19.7] | 2.2 |
| fMRI | Post 1 | 2 | 19.1 | [18.4, 19.7] | 2.2 |
| HR | Post 1 | 2 | 19.1 | [18.4, 19.7] | 2.2 |
| fMRS | Post 2 | 3 | 25.7 | [25.1, 26.3] | 2.2 |
| fMRI | Post 2 | 3 | 25.7 | [25.1, 26.3] | 2.2 |
| HR | Post 2 | 3 | 25.7 | [25.1, 26.3] | 2.2 |
| fMRS | Post 3 | 4 | 32.4 | [31.8, 33.0] | 2.2 |
| fMRI | Post 3 | 4 | 32.4 | [31.8, 33.0] | 2.2 |
| HR | Post 3 | 4 | 32.4 | [31.8, 33.0] | 2.2 |
| Cortisol | Cortisol 4 | 5 | 41.6 | [41.2, 42.1] | 1.6 |
| fMRS | Post 4 | 5 | 43.9 | [43.4, 44.4] | 1.7 |
| fMRI | Post 4 | 5 | 43.9 | [43.4, 44.4] | 1.7 |
| HR | Post 4 | 5 | 43.9 | [43.4, 44.4] | 1.7 |
| fMRS | Post 5 | 6 | 50.6 | [50.1, 51.1] | 1.7 |
| fMRI | Post 5 | 6 | 50.6 | [50.1, 51.1] | 1.7 |
| HR | Post 5 | 6 | 50.6 | [50.1, 51.1] | 1.7 |
| Cortisol | Cortisol 5 | 6 | 60.2 | [59.1, 61.3] | 4.0 |
